# Beyond Nuclear Export: Chromatin-Associated CRM1/XPO1 Links MAPK/ERK Signaling to PRC2 Targeting and Cell-Fate Transitions

**DOI:** 10.64898/2026.12.07.771256

**Authors:** Amanda E. Conway, Dhirendra Kumar, Justin Kosak, Anuj Pandey, Senthilkumar Cinghu, Jonathan Haldeman, R. Scott Williams, Paul A. Wade, Guang Hu, Pengyi Yang, Raja Jothi

**Affiliations:** Epigenetics & RNA Biology Laboratory, National Institute of Environmental Health Sciences, National Institutes of Health, Research Triangle Park, NC 27709, USA; Genome Integrity and Structural Biology Laboratory, National Institute of Environmental Health Sciences, National Institutes of Health, Research Triangle Park, NC 27709, USA; Duke Molecular Physiology Institute, Duke University Medical Center, Durham, NC 27710, USA; School of Mathematics and Statistics, Faculty of Science, The University of Sydney, Sydney 2006, NSW, Australia

## Abstract

How transient extracellular signals interface with chromatin to establish stable epigenetic programs remains poorly understood. Here, we identify a noncanonical, signaling-dependent, chromatin-associated function for the nuclear export receptor Crm1 (Xpo1/Exportin-1) that bridges MAPK/ERK signaling and PRC2-mediated repression of lineage-specifying developmental regulators in mouse embryonic stem cells (ESCs). Crm1 binds genome-wide at genes encoding master regulators of embryonic development, including most Hox genes. Crm1 is recruited to chromatin in a MAPK/ERK-dependent manner, preferentially at PRC2 nucleation sites, where it associates with PRC2 and promotes PRC2 occupancy and activity. Crm1 chromatin association follows prior chromatin binding by Erk2, requires an intact NES-binding groove, and is independent of nucleoporin- and lamina-associated genomic regions. Using a separation-of-function mutant lacking Crm1’s C-terminal extension—which preserves nuclear export but markedly reduces chromatin association—we show that loss of Crm1 chromatin association disrupts proper PRC2 targeting and redistributes H3K27me3 genome-wide without altering global levels. As with loss of MAPK/ERK signaling or PRC2, loss of Crm1’s C-terminal extension does not affect ESC self-renewal but impairs differentiation, underscoring a critical role for the MAPK–Crm1–PRC2 axis in cell-fate transitions. Our findings suggest broader roles for Crm1 in development and disease through mechanisms distinct from its canonical nuclear export function.

## INTRODUCTION

Embryonic stem cells (ESCs) have the unique capacity to self-renew in an undifferentiated pluripotent state yet remain poised to respond to differentiation cues^1^. The pluripotent state of ESCs is maintained by tightly controlled transcriptional networks, regulated by chromatin structure and the epigenome^2–5^. During differentiation, these networks are rewired to repress pluripotency-associated genes and establish lineage-specific gene expression programs controlling cellular identity. Cell signaling is central to this process, underpinning the transcriptional and epigenetic control of most cell fate decisions during development^6–9^, with chromatin serving as a platform for signal integration^10^. Yet, despite extensive characterization of individual signaling pathways and epigenetic regulators, how transient signals directly communicate with chromatin to establish stable epigenetic states—and thus cell fate—is poorly understood.

Among the signaling pathways that govern cell fate decisions during development, the mitogen-activated protein kinase/extracellular signal-regulated kinase (MAPK/ERK) cascade is a key regulator of ESC self-renewal and differentiation, influencing processes such as proliferation and lineage commitment^8,11^. It is required for ESCs to exit self-renewal and initiate differentiation^12–14^. Activation of this pathway triggers a kinase cascade that culminates in phosphorylation and nuclear translocation of ERK1/2 (MAPK3/1), which otherwise remains cytoplasmic^8^. Once in the nucleus, ERK1/2 phosphorylates and activates transcription factors (TFs) and associates with chromatin to regulate gene expression. Dysregulated MAPK/ERK signaling, by driving uncontrolled proliferation, contributes to numerous human cancers^15–17^.

Although much is known about upstream signaling events and downstream transcriptional targets, how ERK1/2 directs epigenetic programs to shape developmental outcomes remains unclear.

Polycomb Repressive Complex 2 (PRC2), a multi-subunit protein complex that establishes transcriptionally repressive chromatin through trimethylation of histone H3 at lysine 27 (H3K27me3), is a key epigenetic regulator of cell fate^18–22^. PRC2 is dispensable for ESC self-renewal but essential for proper differentiation and embryonic development^21–23^. During differentiation, PRC2 represses pluripotency genes and restricts alternative developmental pathways to ensure orderly progression along defined developmental trajectories. Importantly, inactivating and hyperactivating mutations in PRC2 subunits, as well as broader PRC2 deregulation, contribute to diverse human cancers^22,24–26^, highlighting the need for faithful control of PRC2 activity. Precise and context-dependent recruitment of PRC2 to target loci—a process mediated by accessory proteins, DNA elements, pre-existing histone modifications, and non-coding RNAs—is essential for its faithful regulation^27–29^. Yet, the molecular mechanisms directing PRC2 recruitment to specific genomic loci in mammals in response to developmental cues remain unclear^19,27,28^, limiting our understanding of how extracellular signaling instructs stable epigenetic programs.

CRM1 (Chromosomal region maintenance 1), also known as Exportin-1 or XPO1, is a member of the karyopherin-*β* family and serves as the principal nuclear export receptor in eukaryotes^30–32^. It recognizes proteins and RNAs containing leucine-rich nuclear export signals (NESs) and exports them from the nucleus to the cytoplasm *via* the nuclear pore complex (NPC)^33–35^.

Through this canonical function, CRM1 regulates the nucleo-cytoplasmic distribution—and thus the activity—of an estimated 1,000 or more cargoes^36^, including TFs, cell cycle regulators, and tumor suppressors. CRM1 is essential for cell viability, and its dysregulation is implicated in numerous human diseases, most notably cancer^31,37^. CRM1 is overexpressed across a broad spectrum of malignancies, from hematologic cancers (lymphomas, leukemias and multiple myeloma) to cancers of epithelial and mesenchymal origin, including ovarian, breast, lung, prostate, colorectal, and thyroid cancers^37^. Elevated CRM1 levels in these tumor types contribute to aberrant nuclear export, resulting in cytoplasmic sequestration of tumor suppressors, and are often associated with poorer patient outcomes. Small molecule inhibitors of CRM1—such as Leptomycin B (LMB) and the more clinically advanced selective inhibitors of nuclear export (SINE) compounds^37,38^—have shown therapeutic promise in preclinical and clinical settings by restoring nuclear localization and function of tumor suppressors^39–41^.

Remarkably, CRM1 was originally identified in yeast for its essential role in maintaining higher-order chromosome structure^42^, hinting at functions beyond its well-studied role in nuclear export. Consistent with its originally described role, CRM1 has been implicated in diverse nuclear and chromatin-associated activities, including centromere formation^43^, centrosome duplication^44^, chromatin docking at the NPC^45^, mitotic spindle assembly and chromosome segregation^46^, formation of phase-separated nuclear condensates^47,48^, and 3D genome architecture^47^ and T cell activation^49^. Notably, despite lacking a DNA-binding domain, CRM1 localizes on chromatin in leukemias driven by chromosomal translocations involving NES-containing leukemogenic fusion proteins (e.g., CALM-AF10^50^, Nup98-Hoxa9^51^, SET-NUP214^52^). In these contexts, CRM1’s interaction with fusion proteins on chromatin is necessary—and in some cases sufficient^53^—to drive aberrant activation of *HOX* genes and leukemogenesis. While these studies reveal a compelling chromatin-associated function for CRM1 in leukemia, the scope, physiological relevance, and functional significance of chromatin-bound CRM1 in ESCs and during embryonic development remain unexplored.

Here, we report a noncanonical, signaling-dependent, chromatin-associated function for Crm1 in PRC2-mediated repression of developmental genes in mouse ESCs. We find that Crm1 selectively associates with genomic regions encoding master transcriptional regulators of embryonic development, including most *Hox* genes. Its chromatin association requires MAPK/ERK signaling and an intact NES-binding groove, follows prior chromatin binding by Erk2, and occurs independently of nucleoporin-associated genomic regions and lamina-associated domains (LADs). Crm1 is preferentially recruited to PRC2 nucleation sites, where it associates with PRC2 and promotes PRC2 occupancy and activity. Using a separation-of-function mutant lacking Crm1’s C-terminal extension, which preserves nuclear export but markedly reduces chromatin association, we show that chromatin-associated Crm1 is required for proper PRC2 targeting. Disruption of Crm1 chromatin association redistributes H3K27me3 genome-wide without altering its global levels, reducing H3K27me3 at PRC2 target sites while increasing it at dispersed non-target regions. As with the loss of MAPK/ERK signaling or PRC2, deletion of Crm1’s C-terminal extension does not affect ESC self-renewal but impairs differentiation.

Together, our findings reveal a functional link between MAPK/ERK signaling and PRC2-mediated chromatin regulation and highlight a role for the MAPK–Crm1–PRC2 axis in cell-fate transitions. These findings also suggest broader roles for Crm1 in development and disease through mechanisms distinct from its canonical nuclear export function.

## RESULTS

### Crm1 binds to genes encoding master regulators of embryonic development in mouse ESCs

To explore the physiological relevance of Crm1’s chromatin association beyond leukemia, we investigated its genomic occupancy in mouse ESCs. Using biochemical fractionation of ESC protein extracts, we first assessed Crm1’s subcellular localization and found it in the insoluble fraction, enriched for chromatin-associated proteins (**Extended Data Fig. 1a**). Next, to map Crm1’s chromatin interactions genome-wide, we performed ChIP-Seq using a Crm1-specific antibody and identified 1,218 high-confidence Crm1-enriched regions (henceforth referred to as Crm1 binding sites; **Supplementary Table 1**). Crm1 localizes at all four *Hox* loci in ESCs (**Fig. 1a and Extended Data Fig. 1b**), consistent with previous observations in human acute leukemias driven by leukemogenic fusion proteins^50,52^. In addition, Crm1 also binds to a number of other genes (e.g., *Eomes*, *Six1*, *Tbx3*) with critical roles in embryonic development (**Fig. 1a and Extended Data Fig. 1b**), but not to the pluripotency genes *Oct4*, *Sox2*, or *Nanog* (**Extended Data Fig. 1c**). A second biological replicate of Crm1 ChIP-Seq confirmed high reproducibility (R = 0.954; **Fig. 1a and Extended Data Fig. 1b-f**), and ChIP-qPCR analysis of 20 genomic loci further validated the quality and reproducibility of the ChIP-Seq results (**Extended Data Fig. 1g**).

**Fig. 1.**
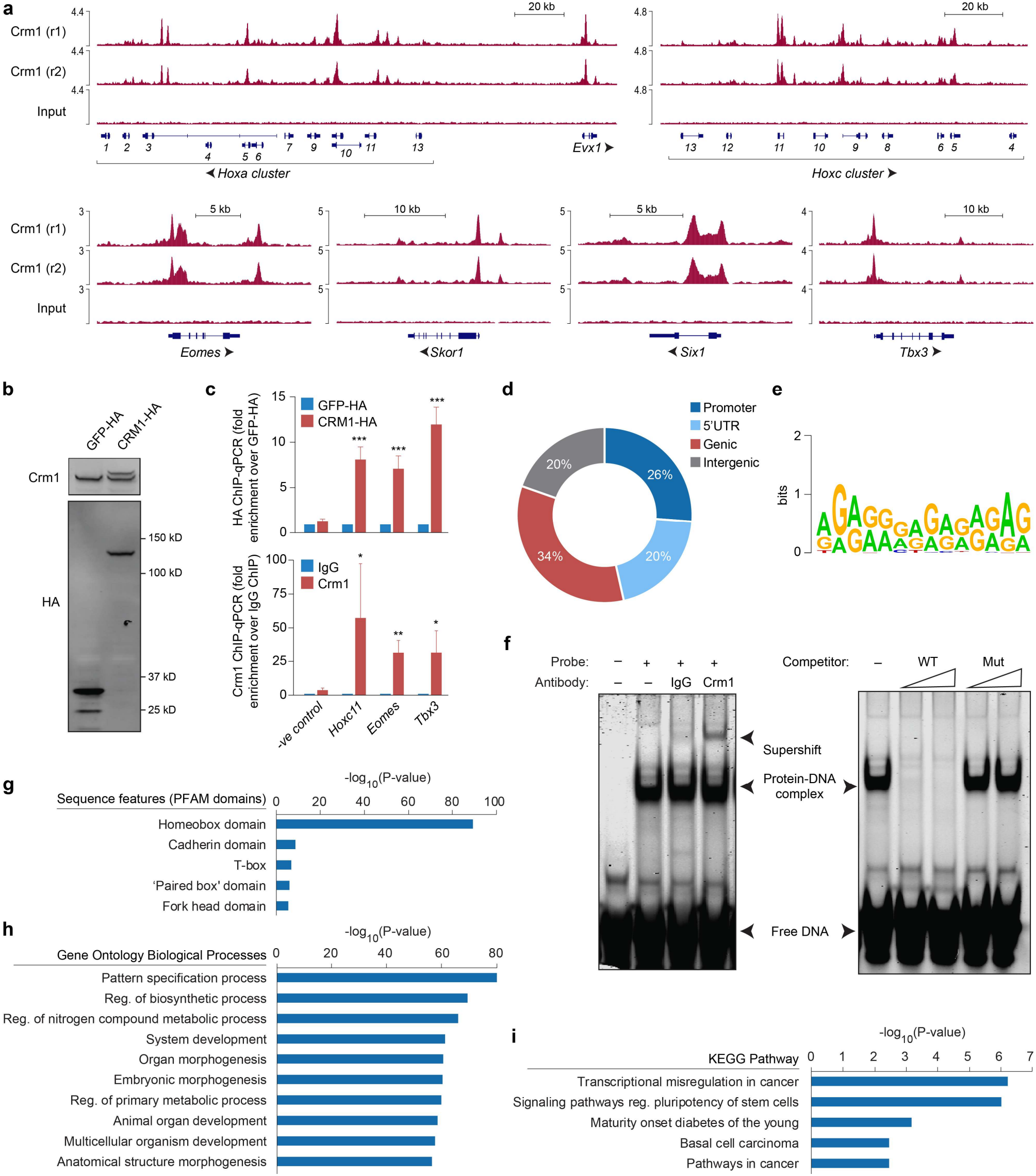
Crm1 binds to genes encoding master regulators of embryonic development in mouse ESCs. **a,** Genome browser tracks showing Crm1 occupancy, determined using ChIP-Seq, at select developmental genes in mouse ESCs. Tracks Crm1 r1 and Crm1 r2 represent biological replicates. ChIP-Seq signals are sequence-depth normalized (reads per million mapped reads [RPM]). **b,** Western blot analysis of Crm1 and HA in mouse ESCs expressing exogenous GFP-HA or human CRM1-HA. **c,** *Top*: ChIP-qPCR analysis of mouse ESCs expressing exogenous GFP-HA or human CRM1-HA using an antibody against HA. Error bars represent SEM of *n* = 3 to 5 biological replicates. *Bottom*: ChIP-qPCR analysis of mouse ESCs using an antibody against Crm1 or IgG. Error bars represent SEM of *n* = 3 to 6 biological replicates. *Adjusted p < 0.05, **Adjusted p < 0.01, ***Adjusted p < 0.001 (two-tailed paired Student’s t-test on log_2_-transformed fold-enrichment values, followed by Benjamini-Hochberg FDR correction). **d,** Genome-wide distribution of Crm1 binding sites (*n* = 1,218). Promoter, 5 kb region upstream of transcription start site (TSS). Genic, region spanning the gene body, excluding the 5’ UTR. **e,** Consensus sequence motif enriched at Crm1 binding sites, as inferred from *de novo* motif analysis. **f,** Electrophoretic Mobility Shift Assay (EMSA) using a fluorophore-labeled double-stranded DNA oligonucleotide containing a GA-rich sequence motif derived from a Crm1 binding site within endogenous *Pou3f2* promoter as a probe, incubated with nuclear extracts from mouse ESCs. *Left*: Supershift assay following addition of 1 μg anti-Crm1 antibody or control IgG per reaction; the anti-Crm1 antibody produces a supershifted protein-DNA complex (lane 4). *Right*: Competition assays performed with 100- or 300-fold molar excess of unlabeled wild-type (WT) or mutant (Mut) oligonucleotide to assess sequence-specific competition for binding to the labeled probe. **g,** Protein domains enriched among proteins encoded by genes targeted by Crm1. **h,** Gene ontology (GO) enrichment analysis of Crm1 target genes. **i,** KEGG pathway enrichment analysis of Crm1 target genes.

Furthermore, ChIP-qPCR using an HA antibody demonstrated that ectopically expressed CRM1-HA binds Crm1 target sites (**Fig. 1b,c**), corroborating the specificity of the Crm1 antibody.

Together, these results establish that Crm1 localizes on chromatin in mouse ESCs.

A systematic analysis of Crm1 binding sites revealed that ∼80% are located near annotated RefSeq genes (**Fig. 1d**), either within 5 kb upstream of transcription start sites or within gene bodies, suggesting a potential role for Crm1 in transcriptional regulation. *De novo* motif analysis identified a GA-rich consensus sequence motif enriched at Crm1 binding sites (**Fig. 1e**). To further investigate the association of Crm1 with these DNA elements, we performed an electrophoretic mobility super shift assay (EMSA) using a fluorophore-labeled double-stranded DNA oligonucleotide containing the GA-rich sequence motif from a Crm1-binding site in the endogenous *Pou3f2* promoter and nuclear extracts from ESCs. We detected a protein-DNA complex that was supershifted in the presence of an anti-Crm1 antibody, but not IgG control (**Fig. 1f**), indicating that Crm1 is associated with the complex. The complex was competed away by excess unlabeled wild-type oligonucleotide, but not by the corresponding mutant oligonucleotide (**Fig. 1f**), indicating sequence-specific recognition of the GA-rich motif by one or more proteins in the complex. These results support the association of Crm1 with a protein-

DNA complex assembled at GA-rich sequences, but do not establish that Crm1 directly binds DNA.

To explore the regulatory potential of Crm1 in ESCs, we analyzed the 563 genes associated with high-confidence Crm1 binding sites (**Supplementary Table 2**). Remarkably, ∼35% (198) of these genes encode TFs, most of which are tissue-specific master regulators of embryonic development, particularly of the central nervous system, heart, limbs, and skeletal system.

These include several members of each of the following key TF families: *Dlx*, *Fox*, *Gata*, *Hmx*, *Hox*, *Lhx*, *Nkx*, *Pax*, *Pitx*, *Prdm*, *Six*, *Sox*, *Tbx*, *Tfap2*, and *Zic*. Functional annotation revealed a strong enrichment for homeobox domain-containing genes (**Fig. 1g**), which encode a family of TFs with essential roles in morphogenesis and embryonic patterning. Specifically, Crm1 binds 106 (45%) of the ∼235 homeobox genes in the genome, including 34 of the 39 *Hox* genes (**Supplementary Table 2**). Gene ontology analysis further showed that Crm1 targets are enriched for genes involved in developmental processes such as pattern specification (**Fig. 1h**).

Additionally, pathway analysis of Crm1 targets revealed significant enrichment in signaling pathways regulating pluripotency and in pathways frequently misregulated in cancer (**Fig. 1i**).

### Chromatin association of Crm1 is dependent on its NES-binding groove

To determine whether Crm1’s occupancy on chromatin is mediated through an NES interaction, we examined the effect of Leptomycin B (LMB)—a potent and specific Crm1 inhibitor—on its chromatin association. LMB inhibits Crm1’s activity by binding to its hydrophobic NES-binding groove, sterically blocking access to the NES binding site. Acute treatment of ESCs with LMB (5 nM, 2.5 h) led to a reduction in Crm1’s chromatin occupancy at ∼ 85% of Crm1 sites (**Fig. 2a-d and Extended Data Fig. 2a,b**), indicating NES-dependent recruitment. Similarly, chromatin occupancy of exogenously expressed CRM1-HA was significantly reduced following acute LMB treatment (**Fig. 2e**). Importantly, this reduction could not be attributed to differences in Crm1-HA protein levels, which remained stable following LMB treatment (**Extended Data Fig. 2c**).

**Fig. 2.**
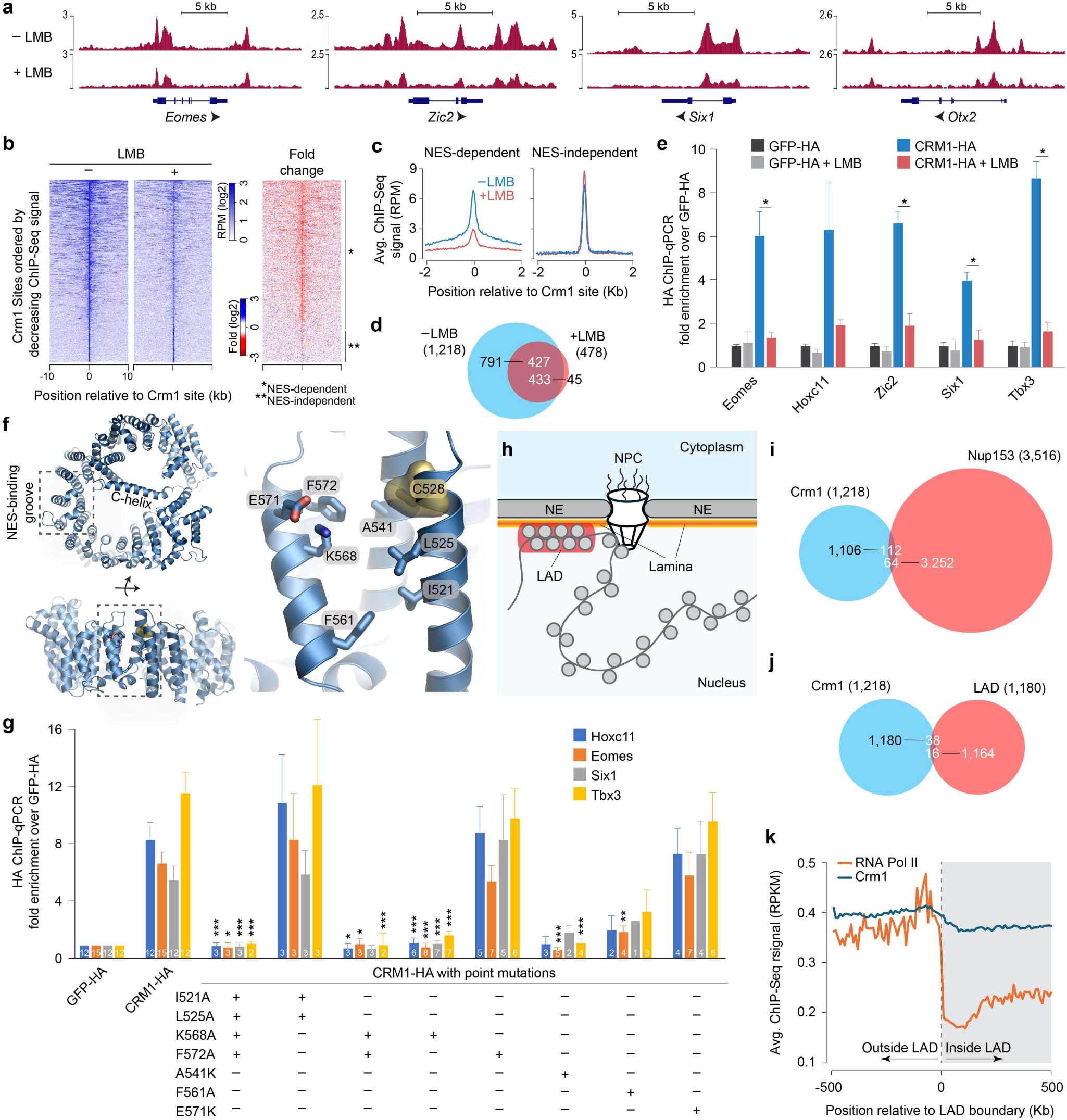
Chromatin association of Crm1 is dependent on its NES-binding groove. **a,** Genome browser tracks showing Crm1 ChIP-Seq signal (RPM) in untreated or LMB-treated mouse ESCs (5 nM; 2.5 h). LMB, leptomycin B. **b,** *Left*: Heatmaps of Crm1 ChIP-Seq signal (RPM) at Crm1 binding sites in untreated or LMB-treated mouse ESCs. Sites are ordered (top to bottom) in decreasing Crm1 ChIP-Seq signal. *Right*: Heatmap showing differences in Crm1 ChIP-Seq signal in LMB-treated vs untreated cells as fold changes. **c,** Average Crm1 ChIP-Seq signal (RPM) at NES-dependent and NES-independent Crm1 binding sites in untreated or LMB-treated cells. **d,** Venn diagram showing the extent of overlap between inferred Crm1 binding sites in untreated vs LMB-treated cells. **e,** ChIP-qPCR analysis of mouse ESCs expressing exogenous GFP-HA or human CRM1-HA, untreated or LMB-treated (10 nM; 4 h), using an antibody against HA. Error bars represent SEM of three biological replicates. *Adjusted p = 0.0651 (two-tailed paired Student’s t-test on log_2_-transformed fold-enrichment values, followed by Benjamini-Hochberg FDR correction). **f,** Ribbon representation of the human CRM1 structure (PDB accession 3GB8^54^). The hydrophobic NES-binding groove (dashed rectangle), C-terminal helical extension (C-helix), and Cys 528 residue (covalently modified by LMB, shown in gold) are highlighted. Also highlighted are residues within the hydrophobic groove of CRM1 that were subjected to point mutation. **g,** ChIP-qPCR analysis of mouse ESCs expressing exogenous human CRM1-HA, without/with indicated point mutations, using an antibody against HA. Error bars represent SEM of *n* = 2 to 12 biological replicates, as noted at the base of each bar. *Adjusted p < 0.05, **Adjusted p < 0.01, ***Adjusted p < 0.001 (two-tailed unpaired Welch’s t-test on log_2_-transformed fold-enrichment values against wild-type Crm1-HA, followed by Benjamini-Hochberg FDR correction). **h,** Schematic illustration of the spatial relationship between the nuclear envelope (NE), nuclear pore complexes (NPCs), lamina-associated domain (LAD), and nuclear compartments. **i,** Venn diagram showing the extent of overlap between Crm1 and Nup153 binding sites^60^ in mouse ESCs. **j,** Venn diagram showing the extent of overlap between Crm1 binding sites and lamina-associated domains^61^ (LADs) in mouse ESCs. **k,** Average ChIP-Seq signal (RPM) for RNAPII or Crm1 across lamina-associated domain (LAD) border regions.

Together, these findings indicate that an accessible NES-binding groove is required for efficient Crm1 chromatin association.

Building on the observation that blocking the NES-binding groove reduces Crm1 chromatin occupancy, we generated CRM1-HA mutants carrying one or more point-mutations within the NES-binding groove and assessed their chromatin-binding ability. ChIP-qPCR using an anti-HA antibody demonstrated that CRM1’s association with chromatin depends on several critical residues within the groove. Notably, mutation of either Lys568 or Ala541—located at the narrowest point of the groove and essential for NES interaction^54–56^—was sufficient to abolish chromatin binding (**Fig. 2f,g and Extended Data Fig. 2d**). Similarly, F561A, a mutation known to disrupt NES interactions^54^, also impaired CRM1 binding. In contrast, I521A, L525A, or F572A mutations did not affect chromatin occupancy. The E571K mutation, highly recurrent in certain types of leukemia and lymphoma^57,58^ and largely dispensable for NES binding^59^, also had no impact. Together, these results reinforce that Crm1’s chromatin association relies on specific residues within the NES-binding groove, which are also essential for nuclear export.

### Chromatin association of Crm1 is independent of NPC and LAD interactions

Crm1 localizes both at the nuclear periphery and within the nucleoplasm. During nuclear export, Crm1 transits through nuclear pore complexes (NPCs)—large multi-protein structures that form transport channels across the nuclear envelope—interacting with several of the ∼30 nucleoporins (Nups) that constitute the NPC^30–32^. Both NPCs and the nuclear lamina—which lines the inner surface of the nuclear envelope and anchors NPCs—interact with chromatin positioned near the nuclear periphery (**Fig. 2h**). One prominent feature of the nuclear periphery is the lamina-associated domains (LADs)—genomic regions in close contact with the nuclear lamina—that typically range in length from 10 kb to 10 Mb (∼0.5 Mb median). Interestingly, despite the proximity of NPCs and the nuclear lamina, genomic regions interacting with NPCs are generally excluded from LADs and vice-versa^62^. Regions that interact with NPCs are enriched for histone modifications associated with active transcription (H3K4me3 and H3K27ac) and depleted of the repressive H3K9me2^63,64^. In contrast, LADs exhibit molecular features typical of heterochromatin, including H3K9me2 enrichment and a marked absence of RNA Polymerase II (RNAPII)^62^.

Given that both Nups—whether NPC-associated or soluble—and LADs interact with chromatin, we asked whether Crm1’s chromatin association occurs through interactions with Nups or LADs. A comparison of binding sites for Crm1 and a nucleoplasmically oriented Nup (Nup153^60^) revealed minimal overlap (**Fig. 2i**), with 83% and 75% of Crm1 sites located at least 10 kb and 25 kb, respectively, from the nearest Nup153 site (**Extended Data Fig. 2e**). Similarly, Crm1 sites showed very little overlap with LADs^61^ (**Fig. 2j**), with 98% and 80% located at least 20 kb and 100 kb, respectively, from the nearest LAD (**Extended Data Fig. 2f**). Notably, Crm1 occupancy was not detectably different between LAD and non-LAD regions (**Fig. 2k**). These findings indicate that, in mouse ESCs, Crm1 chromatin occupancy is largely independent of Nucleoporin-associated genomic regions and LADs.

### Crm1 co-localizes with Erk2 on chromatin

To gain insight into Crm1’s association with chromatin and its potential function, we compared its genome-wide binding profile to published ChIP-Seq datasets for a variety of transcriptional and chromatin regulators^3,65–73^, histone modifications^73,74^, and RNAPII^75^. Among these datasets, Erk2 (Mapk1)—a key effector and an essential component of the MAPK/ERK signaling pathway—showed the strongest correlation with Crm1 (R = 0.86; **Fig. 3a**). Detailed examination of their binding profiles revealed a high degree of concordance both in binding location and signal intensity (**Fig. 3b and Extended Data Fig. 3a**), suggesting extensive co-localization of Crm1 and Erk2 on chromatin. An alternative explanation is that Crm1 and Erk2 might compete for binding the same genomic loci—Crm1 outcompeting Erk2 at a given site in some cells, and Erk2 outcompeting Crm1 at the same site in other cells—producing an apparent co-binding signal due to population-level averaging in ChIP-Seq data. To distinguish between co-occupancy and competition, we performed sequential ChIP (ChIP-Re-ChIP) using antibodies against Crm1 and Erk2, which confirmed their simultaneous presence at shared binding sites on chromatin (**Fig. 3c,d**).

**Fig. 3.**
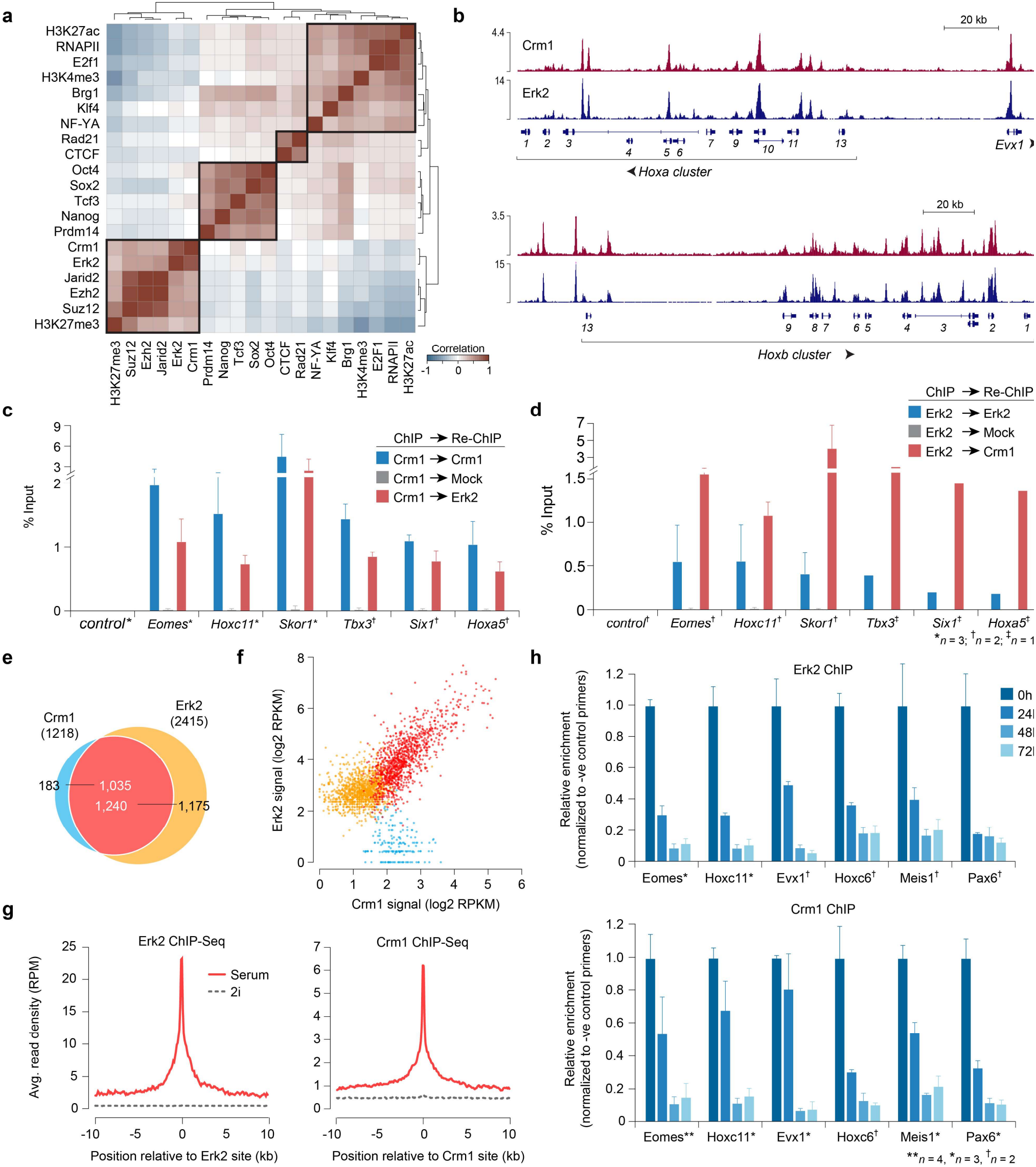
Crm1 co-localizes with Erk2 on chromatin in a MAPK/ERK signaling-dependent manner. **a,** Heatmap of pairwise correlation between ChIP-Seq signals of various transcription regulators and histone modifications at Crm1 binding sites in mouse ESCs. **b,** Genome browser tracks showing ChIP-Seq signals (RPM) for Crm1 and Erk2 at *Hoxa* and *Hoxb* loci in mouse ESCs. **c,d,** Analysis of Crm1 and Erk2 co-occupancy using sequential ChIP (ChIP-Re-ChIP) experiments in mouse ESCs. Error bars represent SEM of indicated number of biological replicates. **e,** Venn diagram showing the extent of overlap between inferred Crm1 and Erk2 binding sites genome-wide in mouse ESCs. **f,** Scatter plot of ChIP-Seq signals for Crm1 and Erk2 at Crm1 and/or Erk2 binding sites. RPKM, Reads Per Kilobase of transcript per Million mapped reads **g,** Average ChIP-Seq signal (RPM) for Erk2 or Crm1 at sites co-localized by Crm1 and Erk2 in mouse ESCs grown in conventional serum-containing medium (serum) or serum-free 2i medium containing PD0325901 (MEK inhibitor). **h,** ChIP-qPCR analysis of Erk2 (*top*) or Crm1 (*bottom*) in mouse ESCs grown in serum medium (0h) or after their transfer from serum to 2i medium (24h, 48h, 72h). Error bars represent SEM of indicated number of biological replicates.

Comparison of Crm1 and Erk2 binding sites revealed that ∼85% of Crm1 sites overlap Erk2 sites, whereas only ∼51% of Erk2 sites overlap Crm1 sites (**Fig. 3e**). About 15% of Crm1 sites lack Erk2 occupancy (“Crm1-only”) and these sites do not contain the GA-rich consensus motif found at sites co-occupied by Crm1 and Erk2 **(Extended Data Fig. 3b,c)**. Furthermore, these sites show no reduction in Crm1 binding upon LMB treatment (**Extended Data Fig. 3d**). In contrast, sites initially classified as “Erk2-only” exhibited low but detectable Crm1 occupancy (**Fig. 3f and Extended Data Fig. 3b**), along with a GA-rich consensus motif similar to that at sites bound by both Crm1 and Erk2 (**Extended Data Fig. 3c**).

These observations suggest that the apparent absence of Crm1 binding at Erk2-only loci likely reflects weak Crm1 ChIP-Seq signal falling below the statistical threshold used for inferring binding sites and/or lower immunoprecipitation efficiency of the Crm1 antibody compared to that for Erk2. Given the detectable Crm1 occupancy and GA-rich motif at these loci, we reclassified Crm1-Erk2 co-bound sites into two categories: (1) “Strong” Crm1-Erk2 sites (Crm1^high^Erk2^high^), defined by robust ChIP-Seq signal for both factors, and (2) “Weak” Crm1-Erk2 sites (Crm1^low^Erk2^low^), originally classified to as Erk2-only but showed low yet reproducible Crm1 signal (**Supplementary Table 3**). Hereafter, we refer to the union of strong and weak Crm1-Erk2 sites as Crm1-Erk2 sites.

### Crm1 binding is dependent on MAPK/ERK signaling

Given the extensive co-localization of Crm1 and Erk2 on chromatin, we asked whether the binding of one factor depends on the other. To test this, we first examined the effect of LMB on Erk2 occupancy and observed no significant change (**Extended Data Fig. 3e**), indicating that Erk2 binding is independent of Crm1. We then assessed whether Crm1 binding requires active MAPK/ERK signaling, which is necessary for nuclear translocation of Erk2 and its subsequent chromatin association. ESCs cultured in defined serum-free “2i” medium—containing PD0325901, a selective and potent inhibitor of Mek1/2 and thus MAPK/ERK signaling—showed complete loss of both Erk2 and Crm1 binding at Crm1-Erk2 sites compared to ESCs cultured in conventional serum-containing medium (**Fig. 3g and Extended Data Fig. 3f-h**). Time-course experiments following the transition from serum to 2i medium revealed progressive loss of Erk2 binding accompanied by corresponding loss of Crm1 binding (**Fig. 3h**). These results demonstrate that Crm1 occupancy at Crm1-Erk2 sites depends on MAPK/ERK signaling. In contrast, Crm1-only sites—lacking Erk2 binding—retain Crm1 binding under 2i conditions (**Extended Data Fig. 3f**), suggesting that Crm1 binding at these loci is independent of MAPK/ERK signaling or may reflect non-specific interactions.

To further investigate the contributions of Erk1 and Erk2 to Crm1 chromatin association, we examined Crm1 occupancy in wild-type and *Erk2*-null ESCs with or without Erk1 knockdown. Crm1 occupancy was significantly reduced in *Erk2*-null cells, whereas Erk1 depletion alone did not detectably alter Crm1 occupancy (**Extended Data Fig. 3i,j**). Additional Erk1 depletion in *Erk2*-null cells did not further reduce Crm1 occupancy. These findings support a role for Erk2 in regulating Crm1 chromatin association but do not establish that this association is exclusively Erk2-dependent.

### Recruitment of Crm1 to chromatin follows Erk2 binding

To determine how Crm1 is recruited to chromatin in a MAPK/ERK-dependent manner, we sought to acutely activate MAPK/ERK signaling in naïve ESCs maintained in 2i medium containing the MEK inhibitor PD0325901. We employed a previously validated system to direct the differentiation of naïve ESCs into epiblast-like cells (EpiLCs)^7,76^ (**Fig. 4a**), in which release from MEK inhibition combined with FGF stimulation triggers rapid MAPK/ERK activation within 5 minutes^7^. Developmentally, naïve ESCs resemble naïve epiblasts of pre-implantation embryo (E4.5)^77^, whereas EpiLCs correspond to early (pre-gastrulation) post-implantation epiblast (E5.5)^7,76^.

**Fig. 4.**
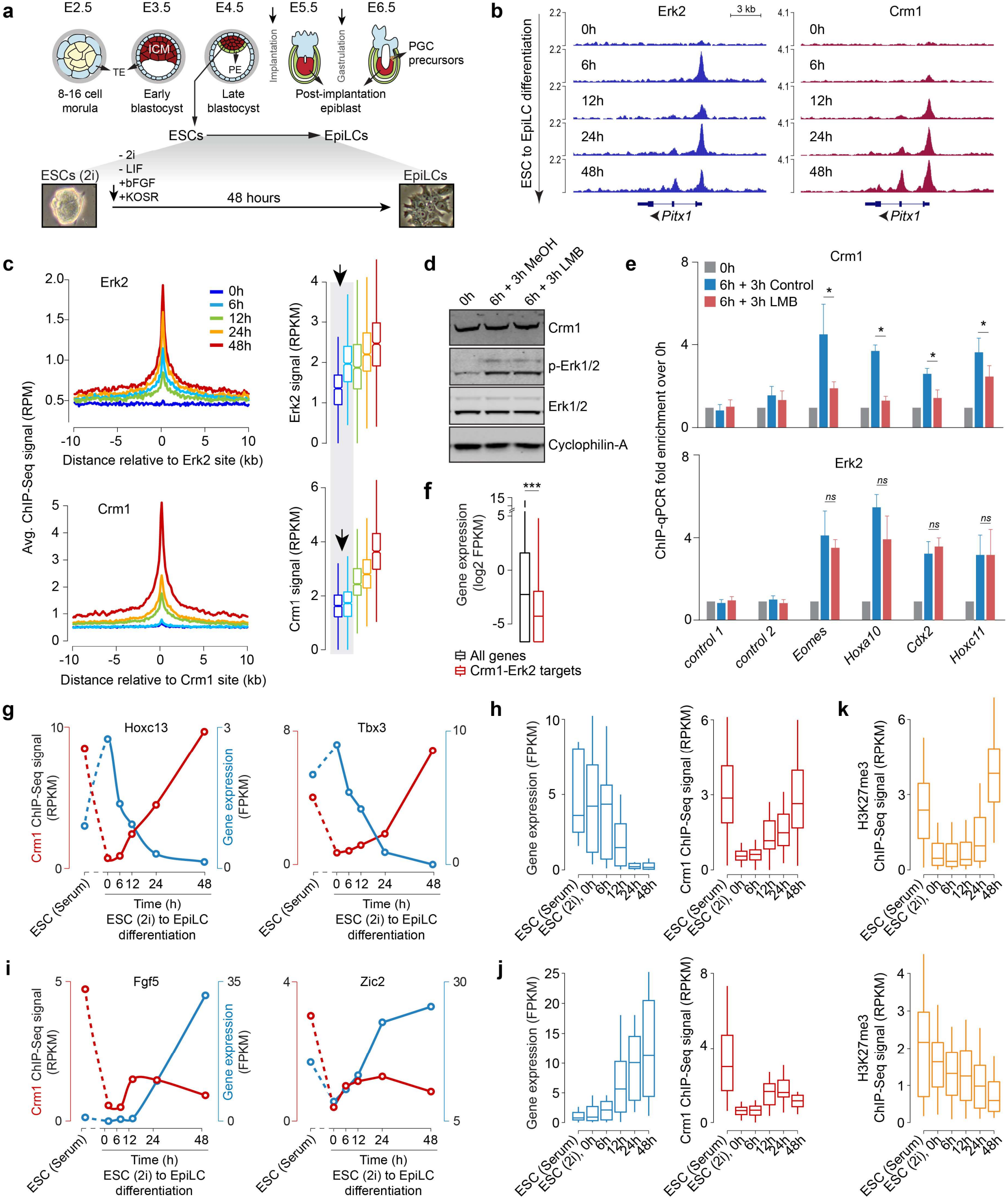
Crm1 binding follows Erk2 binding and is associated with gene repression. **a,** *Top*: Developmental events during early embryogenesis in mouse embryo. *Bottom*: Schematic showing *in vitro* differentiation of naïve ESCs (grown in 2i medium) to EpiLCs. ICM, inner cell mass; TE, trophectoderm; PE, primitive endoderm; PGCs, primordial stem cells. **b,** Genome browser tracks showing ChIP-Seq signals (RPM) for Crm1 and Erk2 at various time-points (0h, 6h, 12h, 24h, and 48h) during naïve ESC-to-EpiLC differentiation capturing the temporal dynamics of the onset of Crm1 and Erk2 occupancy at select genes. **c,** *Left*: Average ChIP-Seq signal (RPM) for Erk2 (*top*) and Crm1 (*bottom*) at sites co-localized by Crm1 and Erk2 at various time-points during naïve ESC-to-EpiLC differentiation. *Right*: Boxplot of distribution of ChIP-Seq signal (RPKM) for Crm1 and Erk2 at these sites. Arrows highlight onset of Erk2 but not Crm1 occupancy by 6h. **d,** Western blot analysis of Crm1 and total/phosphorylated forms of Erk1/2 in mouse ESCs grown in 2i medium (0h) and at 9h during ESC-to-EpiLC differentiation, with the cells subject to mock (control) or LMB treatment (20nM) from 6h to 9h (3h total). **e,** ChIP-qPCR analysis of Crm1 (*left*) or Erk2 (*right*) in cells shown in D. Error bars represent SEM of three biological replicates. *Adjusted p < 0.1 (two-tailed paired Student’s t-test on log_2_-transformed fold-enrichment values, followed by Benjamini-Hochberg FDR correction). **f,** Boxplot of distribution of RNA-Seq expression for all genes or genes bound by Crm1 and Erk2 in ESCs grown in serum medium. FPKM, Fragments Per Kilobase of transcript per Million mapped reads. *Adjusted p = 1.85x10^-14^ (two-tailed Wilcoxon rank-sum test, followed by Benjamini-Hochberg FDR correction). **g,** Temporal dynamics of Crm1 occupancy at *Hoxc13* and *Tbx3* loci during ESC-to-EpiLC differentiation and corresponding gene expression changes. Data for serum-grown ESCs is presented for reference. **h,** *Left*: Boxplot of expression of Crm1-bound genes down-regulated during ESC-to-EpiLC differentiation. *Right*: Boxplot of Crm1 ChIP-Seq read densities (RPKM) within Crm1 binding sites at genes down-regulated during ESC-to-EpiLC differentiation. Data for serum-grown ESCs is presented for reference. **i,** Same as in (g), but for EpiLC markers *Fgf5* and *Zic2*. **j,** Same as in (h), but for genes up-regulated during ESC-to-EpiLC differentiation. **k,** Boxplot of H3K27me3 ChIP-Seq read densities (RPKM) within Crm1 binding sites at genes down/up-regulated (*top*/*bottom*, resp.) during ESC-to-EpiLC differentiation. Data for serum-grown ESCs is presented for reference

To track the temporal dynamics of Crm1 and Erk2 binding during the ESC-to-EpiLC transition, we performed ChIP-Seq for Crm1 and Erk2 at multiple time points over the 48-h ESC-to-EpiLC time course. At 0h, with MAPK/ERK signaling inhibited, neither Erk2 nor Crm1 is bound to chromatin at shared sites (**Fig. 4b and Extended Data Fig. 3f,g**). Following acute activation of MAPK/ERK signaling, Erk2 binding becomes detectable by 6h post-induction, whereas Crm1 binding is not apparent until later time points (**Fig. 4b,c and Extended Data Fig. 4a,b**), indicating that Erk2 binding precedes Crm1 recruitment.

To assess whether Erk2 binding depends on Crm1, we induced ESCs toward EpiLCs for 6h—by when Erk2, but not Crm1, is bound to chromatin—and then treated cells with LMB or mock (control) for an additional 3 hours (total 9h). Crm1 recruitment was impaired in LMB-treated cells compared to control, whereas Erk2 binding remained unchanged (**Fig. 4d,e**), confirming that Erk2 binding is independent of Crm1. Together with our temporal ChIP-Seq data (**Fig. 4c**), these findings support a model in which Crm1 is recruited to chromatin downstream of MAPK/ERK signaling and Erk2 binding.

### Crm1 binding is associated with transcriptional repression

To investigate Crm1’s function on chromatin, we examined expression of genes co-bound by Crm1 and Erk2 in ESCs cultured in conventional serum-containing medium. These Crm1-Erk2 target genes were expressed at very low levels, if at all (**Fig. 4f**), consistent with the observed negative correlation between Crm1 occupancy and markers of active transcription, such as RNAPII and H3K4me3 (**Fig. 3a**). During ESC-to-EpiLC differentiation, increased Crm1 recruitment to chromatin coincided with general downregulation of its target genes (**Fig. 4c and Extended Data Fig. 4c**). This inverse relationship is exemplified by the temporal dynamics at *Hoxc13* and *Tbx3*, where increased Crm1 occupancy accompanies reduced gene expression (**Fig. 4g**). A similar pattern was observed across Crm1 target genes that are down-regulated during the ESC-to-EpiLC transition **(Fig. 4h**).

Building on this connection, we next examined known EpiLC markers—*Otx2*, *Zic2*, and *Fgf5*— which are Crm1 targets in ESCs but become transcriptionally activated during EpiLC differentiation^7^ (**Extended Data Fig. 4d**). We therefore asked whether their activation was accompanied by changes in Crm1 occupancy. ChIP-qPCR analysis showed that Crm1 binding was not re-established at these loci in EpiLCs (**Extended Data Fig. 4e and Fig. 4i**). Reduced Crm1 occupancy was also observed at other Crm1 target genes that are up-regulated during EpiLC differentiation (**Fig. 4j**). In contrast, Crm1 remained associated with genes such as *Hoxc13* and *Eomes*, which remain transcriptionally silent in EpiLCs (**Extended Data Fig. 4d,e**). Together with the positive correlation between Crm1 occupancy and PRC2 subunits (Suz12, Ezh2, and Jarid2) as well as H3K27me3 (**Fig. 3a and Fig. 4f**), these observations support an association between chromatin-bound Crm1 and PRC2-mediated transcriptional repression.

### Crm1 co-localizes and associates with PRC2 on chromatin

To dissect the molecular basis of the correlation between chromatin-associated Crm1 and transcriptional repression, we examined PRC2 occupancy at Crm1 binding sites. ChIP-Seq analysis revealed extensive co-localization of PRC2 components—Suz12, Ezh2, and Jarid2—at Crm1-bound regions, along with enrichment of H3K27me3, indicative of transcriptionally repressed chromatin (**Fig. 5a,b and Extended Data Fig. 5a**). Co-immunoprecipitation (co-IP) of ESC nuclear extracts using a Crm1 antibody confirmed association between Crm1 and PRC2 components (**Fig. 5c**). The specificity of this association was further supported by reciprocal IPs using antibodies against Suz12, Ezh2, and Jarid2 (**Fig. 5d**). Crm1-PRC2 association was retained following DNase treatment (**Fig. 5e**) or RNase treatment (E**xtended Data Fig. 5b),** arguing against a requirement for DNA or RNA to maintain the association under these experimental conditions. However, these results do not establish a direct protein–protein interaction, as other proteins could mediate the association.

**Fig. 5.**
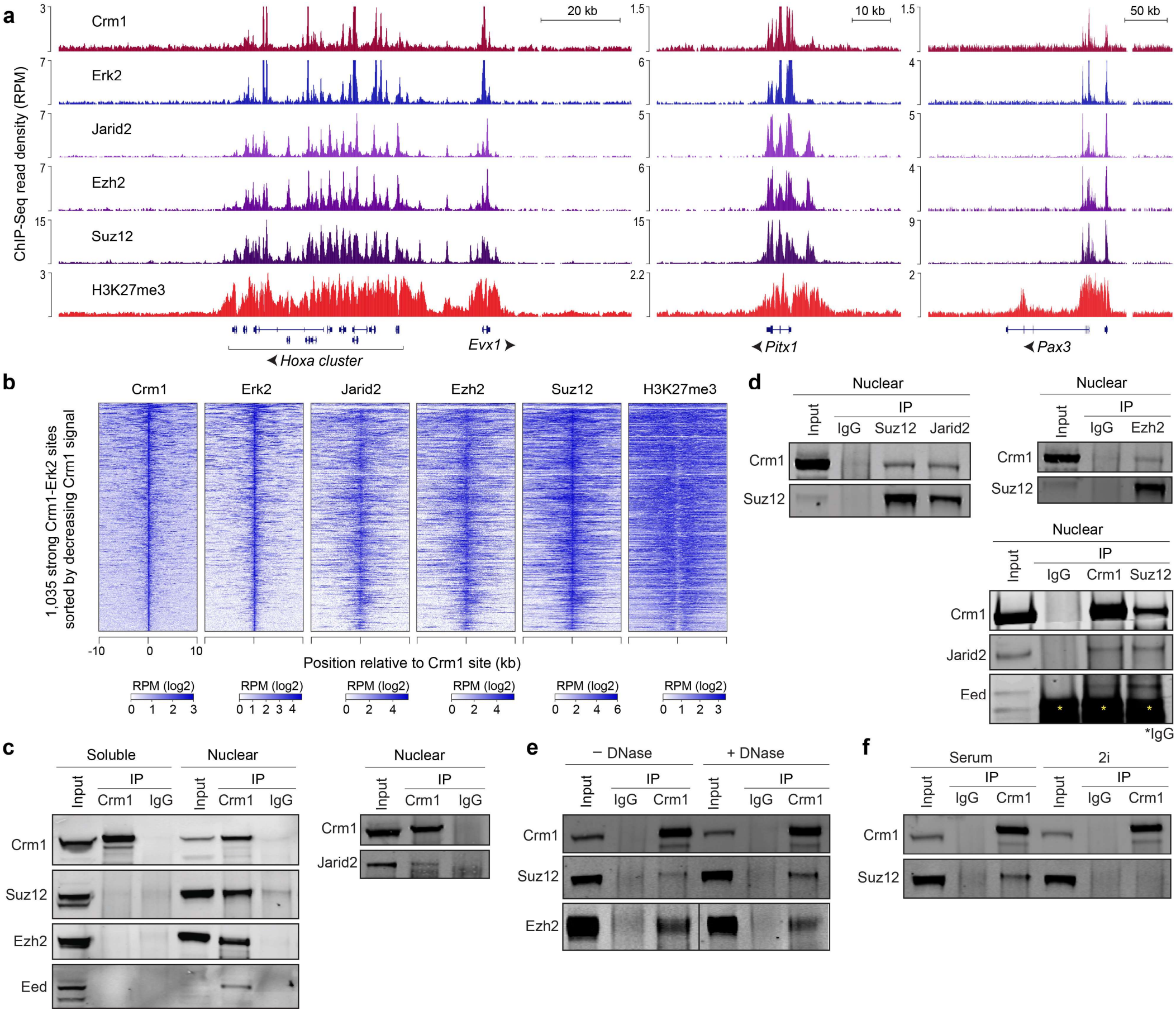
Crm1 co-localizes and associates with PRC2 on chromatin. **a,** Genome browser tracks showing ChIP-Seq signals (RPM) for Crm1, Erk2, PRC2 complex (Jarid2, Ezh2, Suz12), and H3K27me3 at select developmental genes in mouse ESCs. **b,** Heatmaps of ChIP-Seq signals (RPM) for Crm1, Erk2, Jarid2, Ezh2, Suz12, and H3K27me3 at strong Crm1-Erk2 binding sites in mouse ESCs. Sites are ordered (top to bottom) in decreasing Crm1 ChIP-Seq signal. **c,** Western blot analysis of PRC2 subunits (Suz12, Ezh2, Eed, and Jarid2) and Crm1 in soluble and nuclear fractions of cell extracts (input) and anti-Crm1/anti-IgG immunoprecipitated (IP) material from mouse ESCs grown in serum medium. **d,** Western blot analysis of Crm1, Suz12, Jarid2, and Eed in nuclear extracts (input) and anti-Suz12/anti-Jarid2/anti-Ezh2/anti-Crm1/anti-IgG immunoprecipitated (IP) material from mouse ESCs grown in serum medium. **e,** Western blot analysis of Crm1, Suz12, and Ezh2 in nuclear extracts (input) and anti-Crm1/anti-IgG immunoprecipitated (IP) material from mouse ESCs in the absence or presence of DNase treatment. **f,** Western blot analysis of Crm1 and Suz12 in nuclear extracts (input) and anti-Crm1/anti-IgG immunoprecipitated (IP) material from mouse ESCs grown in serum or 2i medium.

In ESCs cultured in 2i medium—in which PRC2 remains chromatin-bound^78,79^ but Crm1 does not (**Fig. 3g**)—Crm1 failed to co-immunoprecipitate Suz12 (**Fig. 5f**), suggesting that the Crm1-PRC2 association likely occurs on chromatin. Consistent with this interpretation, only wild-type CRM1 and the F572A mutant—both capable of binding chromatin—co-immunoprecipitated Suz12, whereas NES groove mutants (K568A or F561A), which are deficient in chromatin binding (**Fig. 2e**), did not (**Extended Data Fig. 5c**). These results demonstrate that Crm1 associates with PRC2 specifically on chromatin.

### Crm1-Erk2 co-occupancy is associated with higher PRC2 occupancy and activity

To investigate whether Crm1 contributes to PRC2 function, we grouped PRC2-bound sites based on the presence or absence of Crm1-Erk2 co-occupancy (**Supplementary Table 4**) and compared PRC2 occupancy and activity between the groups. PRC2 sites co-bound by Crm1-Erk2 exhibited significantly higher Suz12, Ezh2, and Jarid2 occupancy, as well as elevated PRC2 activity (H3K27me3 levels), compared to PRC2 sites lacking Crm1-Erk2 (**Fig. 6a,b and Extended Data Fig. 5d**). These sites also exhibited lower H3K4me3 levels (**Extended Data Fig. 5e**) and were associated with genes with ∼4-fold lower expression on average (**Extended Data Fig. 5f**). Together, these findings suggest that Crm1, in conjunction with Erk2, may promote PRC2 recruitment and/or activity, thereby contributing to transcriptional repression of developmental genes in ESCs.

**Fig. 6.**
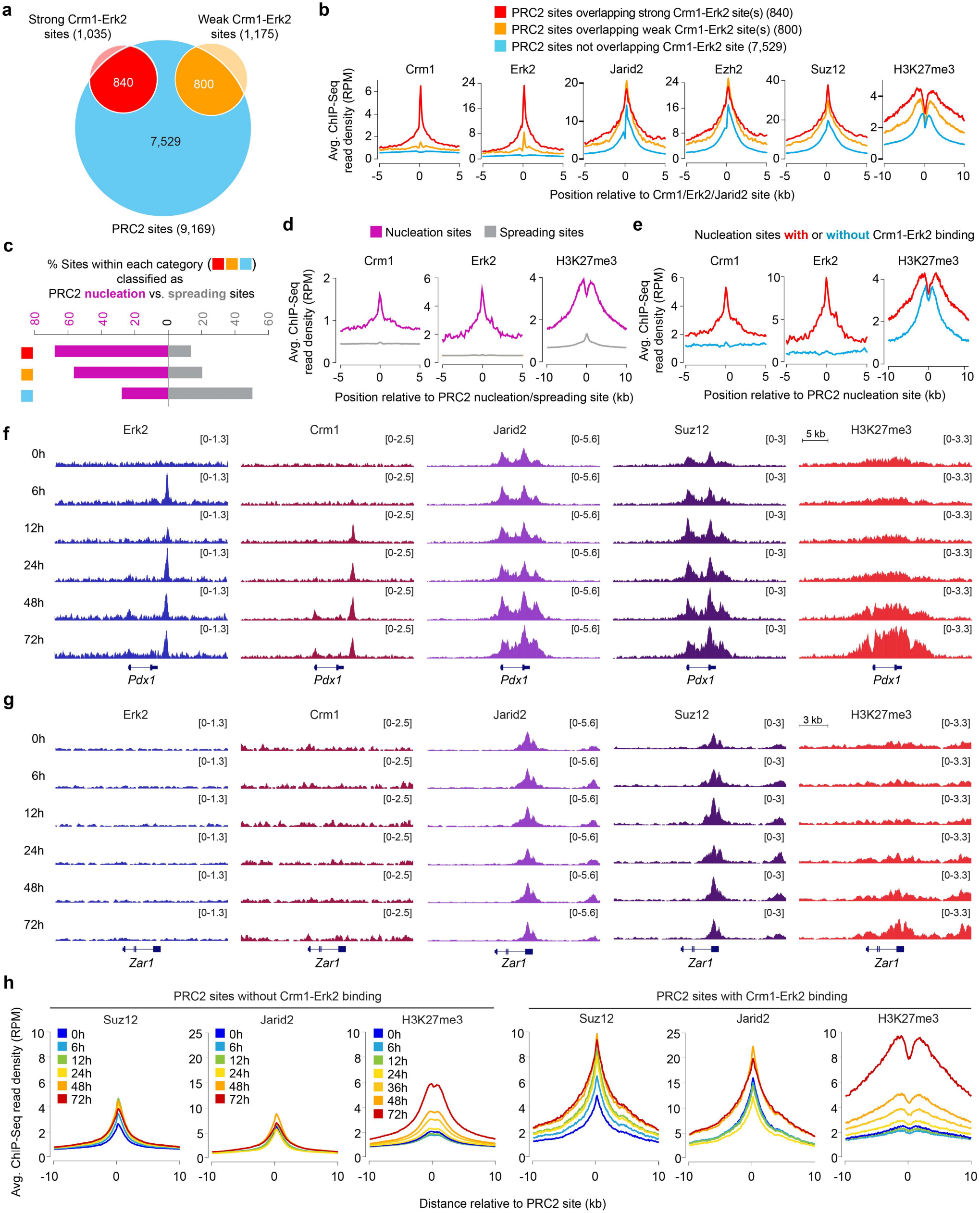
Crm1-Erk2 binding is enriched at PRC2 nucleation sites and precedes increased PRC2 binding and activity. **a,** Venn diagram showing the overlap between PRC2 (Jarid2) and Crm1-Erk2 binding sites genome-wide in mouse ESCs. **b,** Average ChIP-Seq signals (RPM) for Crm1, Erk2, Jarid2, Ezh2, Suz12, and H3K27me3 at PRC2 sites with/without Crm1-Erk2 binding. **c,** Percentage of PRC2 sites, with or without strong/weak Crm1-Erk2 binding, classified as PRC2 nucleation or spreading sites^80^. Color scheme for PRC2 sites (red, orange, blue) same as in (a). **d,** Average ChIP-Seq signals (RPM) for Crm1, Erk2, and H3K27me3 at PRC2 nucleation vs spreading sites. **e,** Average ChIP-Seq signals (RPM) for Crm1, Erk2, or H3K27me3 at PRC2 nucleation sites with/without Crm1-Erk2 binding. **f,g,** Genome browser tracks showing ChIP-Seq signals (RPM) for Crm1, Erk2, Jarid2, Suz12, and H3K27me3 at various time-points during naïve ESC-to-EpiLC differentiation. (**f**) *Pdx1* locus containing a PRC2 nucleation site (**g**) *Zar1* locus containing a PRC2 spreading site. **h,** Average ChIP-Seq signals (RPM) for Jarid2, Suz12, and H3K27me3 at PRC2 sites with/without Crm1-Erk2 binding at various time-points during naïve ESC-to-EpiLC differentiation.

### Crm1-Erk2 binding is enriched at PRC2 nucleation sites and precedes increased PRC2 binding and activity

Although nearly all Crm1-Erk2 target sites exhibit PRC2 binding and activity (**Extended Data Fig. 5a**), fewer than 20% of all PRC2 binding sites are co-bound by Crm1 and Erk2 (**Fig. 6a**). To understand why Crm1 and Erk2 associate with some PRC2-targeted sites but not others, we examined their occupancy at PRC2 “nucleation” versus “spreading” sites. PRC2 nucleation sites, which comprise ∼5% of all PRC2 sites, are the first regions where PRC2 is initially recruited to establish H3K27me3^80^. Following initial PRC2 recruitment to nucleation sites, PRC2 is allosterically activated through its interaction with H3K27me3, leading to spreading of H3K27me3 to neighboring regions—termed PRC2 spreading sites—both proximally and distally *via* long-range 3D chromatin interactions.

Our analysis revealed that PRC2 sites bound by Crm1-Erk2 are significantly more likely to be nucleation sites than those without Crm1-Erk2 binding (odds ratio [OR] 9.1, 95% CI: 7.38−11.22 for strong Crm1-Erk2 binding, and OR 5.05, 95% CI: 4.18−6.1 for weak Crm1-Erk2 binding) (**Fig. 6c**). Crm1 and Erk2 are selectively enriched at nucleation sites compared to spreading sites (**Fig. 6d**), with approximately half of all nucleation sites co-bound by Crm1 and Erk2 versus <1% of spreading sites, indicating Crm1’s preference to associate with nucleation sites. Even among nucleation sites, those co-bound by Crm1 and Erk2 exhibit higher PRC2 activity compared to those without Crm1-Erk2 binding (**Fig. 6e**), suggesting that Crm1 not only preferentially binds nucleation sites but may also enhance PRC2 activity at these loci. Alternatively, this pattern may also reflect Crm1’s affinity for regions with high PRC2 activity.

To assess whether Crm1-Erk2 binding influences PRC2 binding and activity, we performed time-resolved ChIP-Seq for Suz12, Jarid2, and H3K27me3 during the ESC-to-EpiLC transition. At 0h, Suz12 and Jarid2 are detectable on chromatin even in the absence of Crm1 and Erk2 binding (**Fig. 6a,b and Extended Data Fig. 5g**), indicating that Crm1 and Erk2 are not required for initial PRC2 recruitment. PRC2 activity, as measured by H3K27me3, is modest at this stage (**Fig. 6f,g**).

Over time, the recruitment of Erk2 and Crm1 to chromatin is followed by a substantial increase in Suz12 occupancy, a smaller increase in Jarid2 occupancy, and elevated H3K27me3 levels at PRC2 sites co-bound by Crm1-Erk2, compared to those lacking such binding (**Fig. 6f-h**). These findings suggest that chromatin-associated Crm1 may promote PRC2 binding and activity.

### Crm1’s C-terminal extension is required for chromatin association but not nuclear export

To determine whether chromatin-bound Crm1 is necessary for PRC2 activity, we aimed to selectively disrupt Crm1’s chromatin association while preserving its nuclear export function.

Genetic deletion of *Crm1* was not an option because of its essential role in nuclear export and cell viability^31,37^. Point mutations in the NES-binding groove abolish chromatin association (**Fig. 2g**) but also compromise nuclear export, making it difficult to separate the two functions.

Pharmacological inhibitors offered another approach, but available compounds also present limitations. While LMB, Selinexor (KPT-330), and S109 are quite effective in disrupting Crm1’s chromatin association, they also impair nuclear export, are cytotoxic, and—in the case of Selinexor and S109—promote proteasome-mediated degradation of Crm1^52,81–83^. In contrast, SP100030 and SPC-839 exert minimal impact on nuclear export, cell viability, and Crm1 abundance, but only partially reduce Crm1’s chromatin association (∼30-50%)^49^. Thus, we sought a strategy that specifically eliminates Crm1’s chromatin association without affecting nuclear export, allowing direct assessment of Crm1’s contribution to PRC2 function on chromatin.

Structurally, CRM1 comprises 1071 amino acids arranged into 21 HEAT repeats (or 20, depending on the numbering convention), forming an α-solenoid architecture^54,84^ (**Fig. 2f**). Its C-terminal helical extension (residues 1028–1071) is thought to confer conformational flexibility by stabilizing unliganded CRM1 in an inactive conformation that is incompatible with substrate binding^85–88^. This region is considered dispensable for NES recognition and is not required for CRM1’s interaction with RanGTP, suggesting that its primary role is conformational regulation rather than core assembly of the export complex^85–88^. To test whether the C-terminal extension is required for chromatin binding and/or PRC2 association, we generated a truncation mutant lacking residues 1028–1071 (CRM1ΔC-term-HA) and expressed it in mouse ESCs. Co-IP and ChIP-qPCR using an anti-HA antibody showed that the C-terminal extension is necessary for both PRC2 association and chromatin binding (**Fig. 7a and Extended Data Fig. 6a**).

**Fig. 7.**
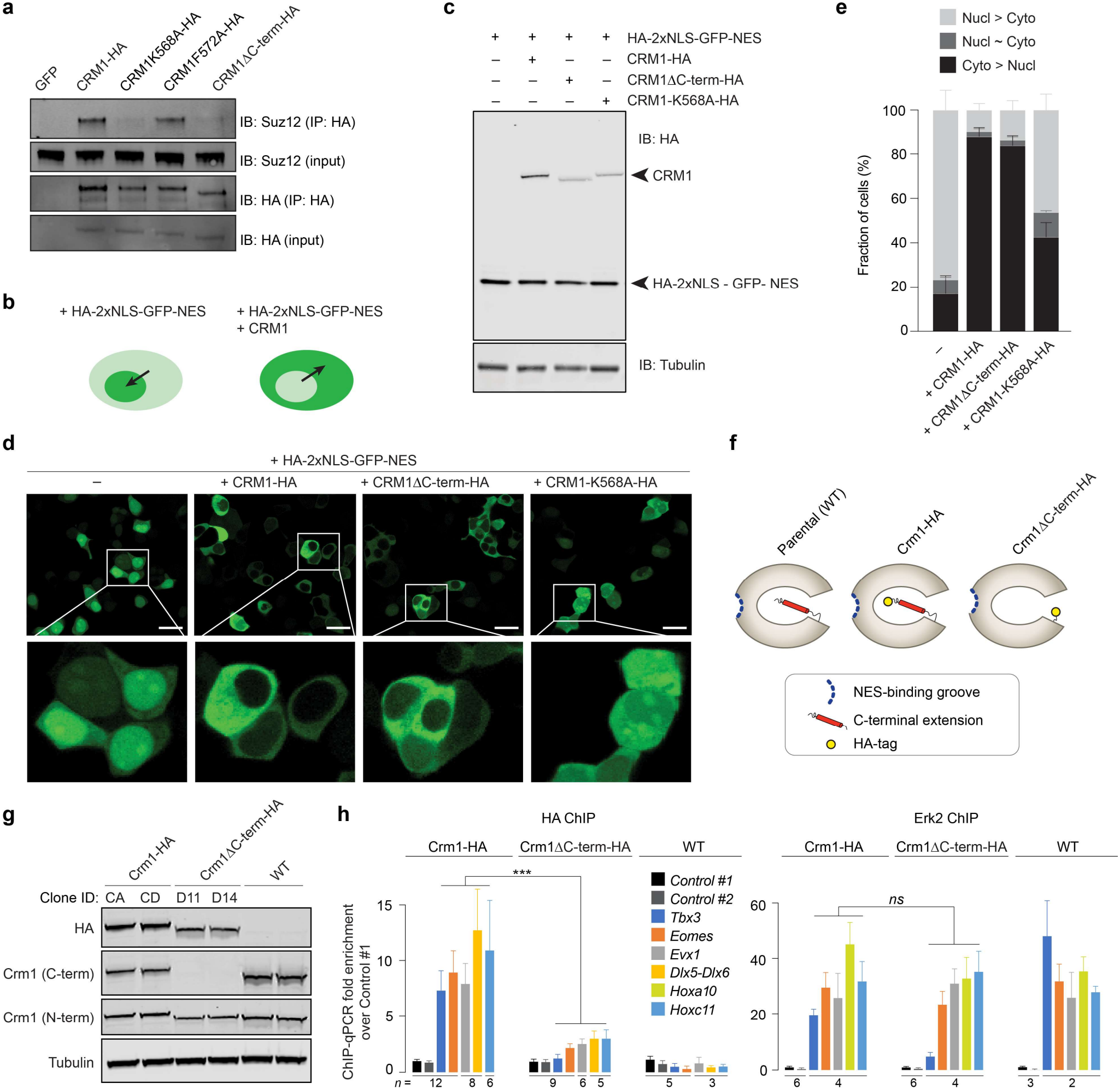
Crm1’s C-terminal extension is required for chromatin association but not nuclear export. **a,** Western blot analysis of PRC2 subunit Suz12 and HA in cell extracts (input) and anti-HA immunoprecipitated (IP) material from mouse ESCs expressing exogenous human CRM1-HA without/with point mutations or C-terminal extension. Cells were grown in conventional serum-containing medium. ESCs expressing exogenous GFP were used as a control. **b,** Cartoon representation of GFP expression in cells expressing exogenous HA-2xNLS-GFP-NES without (left) or with (right) exogenous CRM1. **c,** Western blot analysis of HA in HEK293T cells expressing (1) exogenous HA-2xNLS-GFP-NES and (2) exogenous CRM1-HA, CRM1ΔC-term-HA, or CRM1-K568A-HA (mutant with impaired NES binding). **d,** Representative images of immunostaining of GFP in HEK293T cells expressing (1) exogenous HA-2xNLS-GFP-NES and (2) exogenous CRM1-HA, CRM1ΔC-term-HA, or CRM1-K568A-HA (mutant with impaired NES binding). Scale bar, 20 µm. **e,** Quantitation of fraction of cells based on relative expression of GFP in nuclear vs cytoplasmic compartments. Error bars represent SEM of three biological replicates. **f,** Cartoon representation of Crm1 in wild-type cells (WT; *left*), cells expressing endogenous full-length Crm1 with an HA tag at its C-terminus (Crm1-HA; *middle*), and cells expressing endogenous truncated Crm1 lacking C-terminal extension (amino acids 1025-1071) with an HA tag at its C-terminus (Crm1ΔC-term-HA; *right*). **g,** Western blot analysis of ESCs expressing endogenous WT Crm1, Crm1-HA, or Crm1ΔC-term-HA using antibodies against HA, Crm1’s C- or N-terminal, or Tubulin. **h,** ChIP-qPCR analysis of ESCs expressing endogenous WT Crm1, Crm1-HA, or Crm1ΔC-term-HA using an antibody against HA (*left*) or Erk2 (*right*). Error bars represent SEM of *n* = 2 to 12 biological replicates, as noted at the bottom. ***p = 7.3 x 10^-4^ (paired two-tailed Student’s t-test)

To confirm that removal of the C-terminal extension does not impair nuclear export, we performed nuclear export assays in HEK293T cells using a GFP reporter containing two nuclear localization signals (2× NLS) and a NES. Under basal conditions, the reporter is predominantly nuclear; overexpression of exogenous wild-type CRM1 shifts it to cytoplasm, reflecting active export (**Fig. 7b-e**). In contrast, overexpression of a known NES-binding–deficient mutant K568A led to impaired export of the reporter, consistent with previous findings^55,89^. Importantly, overexpression of the CRM1ΔC-term-HA exported the GFP-NES reporter as efficiently as full-length CRM1 (**Fig. 7b-e**). Collectively, these results establish that the C-terminal extension is not critical for nuclear export, allowing functional separation of its chromatin- and export-related roles.

To confirm the requirement of the C-terminal extension for chromatin association in an endogenous setting, we used CRISPR/Cas9 technology to generate ESC lines in which the last exon of endogenous *Crm1—*encoding the C-terminal extension (amino acids 1025-1071)*—*was replaced in-frame with an HA tag (*Crm1*ΔC-term-HA) (**Fig. 7f**). As a control, we also generated ESC lines expressing full-length *Crm1* with a C-terminal HA tag (*Crm1*-HA). Two independent clones of each genotype—*Crm1*-HA (clones CA and CD) and *Crm1*ΔC-term-HA (clones D11 and D14)—were selected for further analysis.

Immunoblotting confirmed HA expression in *Crm1*-HA and *Crm1*ΔC-term-HA cells and successful deletion of the C-terminal extension in *Crm1*ΔC-term-HA cells (**Fig. 7g**). ChIP-qPCR using an anti-HA antibody showed that removal of the C-terminal extension markedly reduced Crm1’s chromatin association, with only minimal residual binding detected (**Fig. 7h**). This loss of binding was not due to impaired MAPK/ERK signaling, as levels of total and phosphorylated Erk2 were comparable between *Crm1*ΔC-term-HA and control *Crm1*-HA cells (**Extended Data Fig. 6b**). Consistent with our earlier observation that Erk2 binds chromatin independently of Crm1 and precedes Crm1 recruitment (**Fig. 4b-e**), Erk2 chromatin occupancy also remained comparable in *Crm1*ΔC-term-HA and control *Crm1*-HA cells (**Fig. 7h**).

This loss of Crm1 chromatin association also could not be attributed to altered PRC2 abundance, as protein levels of PRC2 subunits were comparable between *Crm1*ΔC-term-HA and control *Crm1*-HA cells (**Extended Data Fig. 6b**). Additionally, MEK1—an endogenous NES-containing cargo of Crm1—localized appropriately to the cytoplasm in both *Crm1*-HA and *Crm1*ΔC-term-HA ESCs (**Extended Data Fig. 6c**), indicating intact nuclear export function.

Finally, *Crm1ΔC-term-HA* ESCs displayed normal morphology in both serum and 2i conditions and showed no proliferation defects **(Extended Data Fig. 6d,e)**, further demonstrating that deletion of the C-terminal extension does not impair Crm1’s essential nuclear export function. Together, these findings establish that Crm1’s C-terminal extension is specifically required for Crm1’s chromatin association and that its targeted removal provides a means to dissect Crm1’s chromatin-specific roles without compromising its canonical nuclear export activity.

### Chromatin-associated Crm1 contributes to proper PRC2 activity during ESC differentiation

Although PRC2 is dispensable for ESC self-renewal, it is essential for differentiation^21–23^. If chromatin-bound Crm1 contributes to PRC2 activity, we reasoned that it might also be required for ESC differentiation. To test this, we challenged *Crm1*ΔC-term-HA ESCs to undergo EpiLC differentiation. ChIP-qPCR analysis using an anti-HA antibody confirmed that *Crm1*ΔC-term-HA occupancy was reduced to near-background levels at sites normally bound by full-length Crm1 in EpiLCs (**Fig. 8a**). Immunostaining of HA demonstrated that this reduction is not due to mislocalization, as both Crm1ΔC-term-HA and Crm1-HA exhibited similar subcellular distributions (**Extended Data Fig. 7a**). ChIP-Seq analysis of HA further revealed a genome-wide loss of Crm1 binding in *Crm1*ΔC-term-HA EpiLCs (**Fig. 8b,c and Extended Data Fig. 7b,c**).

**Fig. 8.**
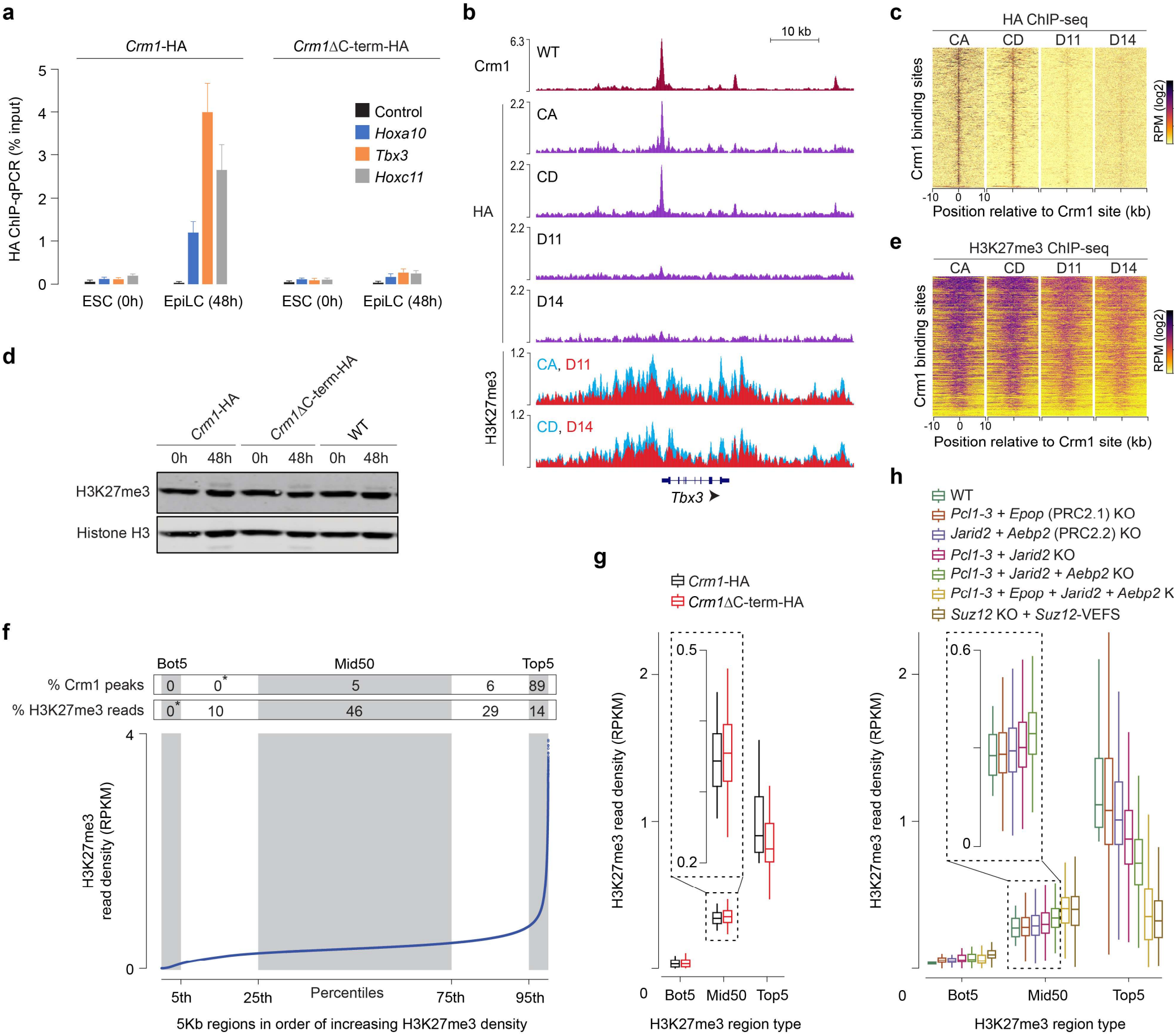
Chromatin-associated Crm1 contributes to proper PRC2 activity during ESC differentiation. **a,** ChIP-qPCR analysis of cells expressing endogenous Crm1-HA or Crm1ΔC-term-HA using an antibody against HA at 0h and 48h post induction of ESC-to-EpiLC differentiation. Error bars represent SEM of three biological replicates. **b,** Genome browser tracks showing Crm1, HA, and H3K27me3 occupancy at *Tbx3* locus in cells expressing endogenous WT Crm1, Crm1-HA (clones CA and CD), or Crm1ΔC-term-HA (clones D11 and D14) 48h post EpiLC induction. **c,** Heatmaps of HA ChIP-Seq read density at Crm1 binding sites in cells expressing endogenous Crm1-HA (clones CA and CD) or Crm1ΔC-term-HA (clones D11 and D14) 48h post EpiLC induction. **d,** Western blot analysis of H3K27me3 in 2i-grown ESCs (0h) and EpiLCs (48h) expressing endogenous WT Crm1, Crm1-HA, or Crm1ΔC-term-HA. **e,** Heatmaps of H3K27me3 ChIP-Seq read density at Crm1 binding sites in cells expressing endogenous Crm1-HA (clones CA and CD) or Crm1ΔC-term-HA (clones D11 and D14) 48h post EpiLC induction. **f,** Plot of average H3K27me3 signal (RPKM) within 5 kb regions spanning the entire genome. Regions are ordered based on increasing H3K27me3 density in wild-type ESCs. The ordered regions are divided into percentile groups (alternating gray and white). The bottom (Bot5) and top (Top5) percentile regions are marked, as well as the middle 50 percentiles (Mid50). Above the graph, each region is annotated with the percentage of total Crm1 sites overlapping the region, and percentage of total H3K27me3 reads within the region. **g,** Box plot of H3K27me3 read densities (RPKM) for the Bot5, Mid50 and Top5 regions defined in (f) for the indicated cell lines. Boxes extend from first to third quartile with a band marking the median. Whiskers extend to values up to 1.5 interquartile distances from box. **h,** Same as in (g) using published H3K27me3 dataset for indicated ESC lines^78^.

Notably, although global H3K27me3 levels remained unchanged in *Crm1*ΔC-term-HA EpiLCs (**Fig. 8d**), H3K27me3 was markedly reduced at PRC2 target loci compared with *Crm1*-HA EpiLCs (**Fig. 8b,e and Extended Data Fig. 7b,d**). These results suggest a global redistribution of H3K27me3 in *Crm1*ΔC-term-HA EpiLCs in the absence of Crm1 binding.

To examine this redistribution in detail, we ranked all 5-kb genomic regions by H3K27me3 read density in wild-type ESCs. The top 5% of these regions displayed distinctly higher H3K27me3 enrichment and overlapped with 89% of Crm1 binding sites (**Fig. 8f**). Although these regions are highly enriched for H3K27me3, a substantial portion of H3K27me3 reads was broadly distributed across the genome. For instance, the middle 50% of 5-kb regions accounted for 46% of all H3K27me3 reads but contained only 5% of Crm1 binding sites. Comparative analysis between *Crm1*ΔC-term-HA and *Crm1*-HA EpiLCs revealed that loss of Crm1 binding in *Crm1*ΔC-term-HA cells selectively reduced H3K27me3 at Crm1-enriched, top-ranked regions, while regions with lower, more dispersed H3K27me3 showed a modest increase (**Fig. 8g**). This redistribution pattern closely matches that seen in cells lacking one or more non-core PRC2 subunits^78,90^ (**Fig. 8h**). Given that most H3K27me3-marked histones reside in regions lacking detectable PRC2 binding^78^, these results support a model in which chromatin-bound Crm1— analogous to non-core PRC2 subunits^78,90^—enhances PRC2 target specificity by concentrating its activity at defined genomic regions, potentially by stabilizing and/or tethering the PRC2 complex at its target sites.

### Chromatin-associated Crm1 is required for proper ESC differentiation

Although *Crm1*ΔC-term-HA ESCs displayed normal self-renewal (**Extended Data Fig. 6d,e**), their ability to differentiate into EpiLCs was severely compromised compared to control cells (**Fig. 9a**). This differentiation defect correlated with incomplete repression of key pluripotency regulators—including *Nanog*, *Tbx3*, *Prdm14*, *Esrrb*, *Klf4*, and *Tcfcp2l1*—that maintain the undifferentiated ESC state (**Fig. 9b**). In contrast, EpiLC-specific genes were properly induced (**Fig. 9c**). These findings are consistent with a forward genetic screen in haploid ESCs showing that premature termination of Crm1 transcription before its last exon (encoding the C-terminal extension) results in persistent self-renewal even under differentiation-permissive conditions^91^.

**Fig. 9.**
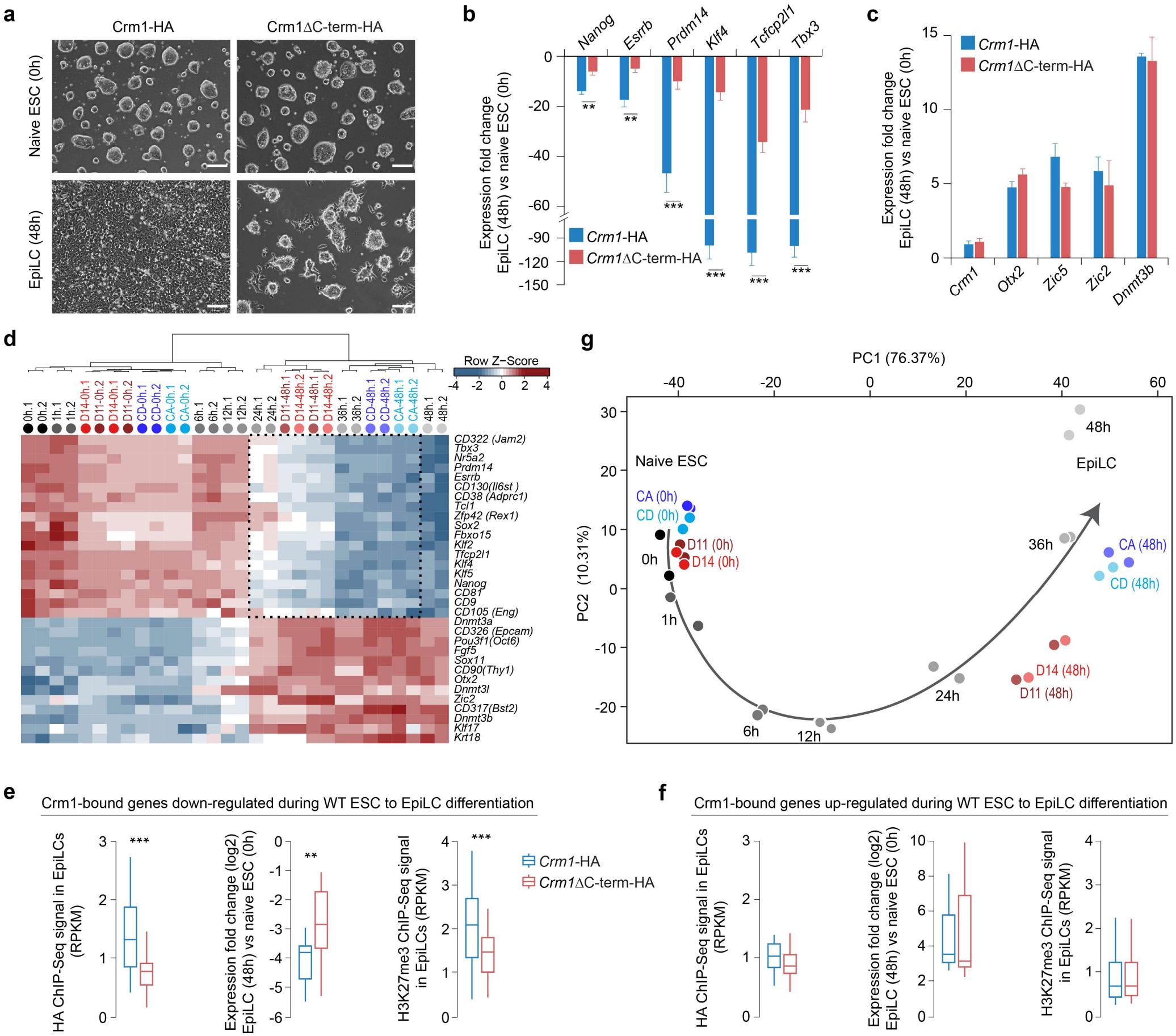
Chromatin-associated Crm1 is required for proper ESC differentiation. **a,** Morphology of naïve ESCs (0h; *top*) and EpiLCs (48h; *bottom*) expressing endogenous full-length Crm1 or truncated Crm1 lacking C-terminal extension (Crm1-HA and Crm1ΔC-term-HA, respectively). Scale bar, 100µm. **b,c,** RT-qPCR analysis of relative expression of genes associated with naïve pluripotent state (ESCs; b) or post-implantation epiblasts (EpiLCs; c). Data are normalized to *Actin*. Error bars represent SEM of three biological replicates. **Adjusted p < 0.01 ***Adjusted p < 0.001 (two-tailed paired Student’s t-test on log_2_-transformed fold-enrichment values, followed by Benjamini-Hochberg FDR correction). **d,** Heatmap showing expression (RNA-Seq) of select genes and cell surface markers associated with naïve pluripotent state and post-implantation epiblasts^7^ in cells expressing endogenous full-length Crm1 (CA and CD) or truncated Crm1 lacking C-terminal extension (D11 and D14) at 0h and 48h post ESC-to-EpiLC induction in relation to temporal changes in expression during ESC-to-EpiLC differentiation of WT cells (0h to 48h). **e,** *Left*: Boxplots showing, from left to right, HA ChIP-seq read density (RPKM), gene expression fold change, and H3K27me3 ChIP-seq read density (RPKM) at Crm1-bound genes downregulated during wild-type (WT) ESC-to-EpiLC differentiation, in EpiLCs expressing endogenous Crm1-HA or Crm1ΔC-term-HA. **p = 0.0086, ***p < 3.1 x 10^-12^ (two-tailed Wilcoxon rank-sum test). **f,** Same as in (e), but for Crm1-bound upregulated genes during WT ESC-to-EpiLC differentiation. **g,** PCA of the RNA-Seq datasets used in (d). Dimensionality reduction was carried out using the top 1000 genes with the highest coefficient of variation in expression across samples. Each data point represents a biological replicate.

To further characterize this differentiation defect, we performed genome-wide expression analyses, which confirmed that ESC identity genes and ESC-specific surface markers (e.g., *CD322*, *CD38*, and *CD105*) were only partially repressed in *Crm1*ΔC-term-HA EpiLCs (**Fig. 9d**), whereas differentiation-associated genes (e.g., *Dnmt3a*/*b*, *Fgf5*, *Zic2*, *Otx2*, and *Oct6*) and EpiLC-specific surface markers (e.g., *CD326*, *CD90*, and *CD317*) were comparably induced in *Crm1*ΔC-term-HA and *Crm1*-HA EpiLCs. To further examine the relationship between Crm1 chromatin association and gene expression, we grouped Crm1-bound genes according to their expression dynamics during wild-type ESC-to-EpiLC differentiation. In *Crm1*ΔC-term-HA EpiLCs, reduced Crm1 occupancy was associated with incomplete repression of lineage-associated genes (**Fig. 9e**), whereas EpiLC-associated genes, including *Fgf5*, *Zic2*, and *Otx2*, were appropriately induced (**Fig. 9f**). Principal component analysis (PCA) and unsupervised hierarchical clustering showed that the transcriptome of *Crm1*ΔC-term-HA EpiLCs closely resembles that of wild-type cells at 24h post EpiLC induction (**Fig. 9d,g**)—a stage prior to full exit from naïve pluripotency, which typically occurs around 36 hours^7^. Although the C-terminal truncation preserves nuclear export, it is conceivable that compensatory mechanisms may partially buffer the resulting differentiation defects, potentially underestimating the full impact of Crm1’s chromatin-associated function.

These findings demonstrate that loss of the Crm1 C-terminal extension impairs ESC differentiation. Taken together with its requirement for proper PRC2 activity, these results establish that chromatin-bound Crm1—like PRC2 subunits Suz12^92^, Ezh2^93^, Eed^94^, and Jarid2^66,95,96^—is dispensable for ESC self-renewal but essential for proper ESC differentiation

## DISCUSSION

How transient extracellular signals are converted into stable epigenetic programs that shape developmental outcomes remains poorly understood. Our study identifies a noncanonical, MAPK/ERK-dependent, chromatin-associated function for Crm1 that links MAPK/ERK signaling to PRC2-mediated repression of developmental genes in mouse ESCs.

### Crm1 links MAPK/ERK signaling to PRC2 targeting

We show that Crm1 is recruited to chromatin in a MAPK/ERK-dependent manner, preferentially at PRC2 nucleation sites. This recruitment is preceded by Erk2 binding, as evidenced by the sequential recruitment of Erk2 and Crm1 (**Fig. 4b,c,e and Extended Data Fig. 4b**), suggesting a stepwise mechanism by which signaling activation precedes the assembly of a chromatin-associated complex that includes Crm1 and PRC2. Chromatin-associated Crm1 promotes PRC2 occupancy and H3K27me3 deposition at target loci. Disruption of Crm1 chromatin association results in PRC2 mistargeting and redistribution of H3K27me3 to non-target regions (**Fig. 8b-g and Extended Data Fig. 7b-d**), while global PRC2 abundance and overall H3K27me3 levels remain essentially unchanged (**Extended Data Fig. 6b and Fig. 8d**). These findings suggest that Crm1 primarily influences the fidelity of PRC2 genomic targeting rather than its overall enzymatic activity, potentially by stabilizing or tethering PRC2 at nucleation sites and limiting ectopic H3K27me3 deposition. This phenotype resembles that observed in mouse ESCs lacking non-core PRC2 subunits, in which global H3K27me3 levels are maintained despite reduced PRC2 targeting specificity and redistribution of H3K27me3 across the genome^78,90^.

A previous study in mouse ESCs showed that loss of Erk1/2 activity reduces Ezh2 and Jarid2 occupancy and H3K27me3 levels at developmental genes, whereas Erk2 re-expression restores these features, suggesting that ERK signaling influences PRC2 targeting or maintenance^72^. Our findings extend this work by identifying chromatin-associated Crm1 as a potential mediator of the relationship between ERK signaling and PRC2 regulation. Together with the impaired PRC2 occupancy upon disruption of Crm1 chromatin association, our findings support a model in which Crm1 links ERK signaling to PRC2-mediated chromatin regulation.

While Erk2 is often associated with transcriptional activation through phosphorylation of sequence-specific TFs and RNAPII^8,72,97^, we find that its co-occupancy with Crm1 on chromatin is associated with PRC2-mediated transcriptional repression, consistent with reports that ERK2 can act as a transcriptional repressor in certain contexts^98^. This highlights the context-dependent versatility of signaling effectors and suggests that MAPK/ERK outputs are shaped not only by target-specific TFs but also by chromatin-associated cofactors such as Crm1.

Together, these results reveal an additional layer of regulatory complexity whereby MAPK/ERK signaling can influence both sequence-specific TF networks and chromatin-modifying complexes to orchestrate cell-fate transitions.

Although TFs are traditionally considered the primary mediators of MAPK/ERK signaling^8^, our findings identify Crm1 as an additional regulator downstream of this pathway. The MAPK–Crm1–PRC2 axis may therefore provide a mechanism through which transient extracellular cues can influence PRC2 targeting and contribute to stable epigenetic states.

Crm1’s role in PRC2 targeting may also intersect with other chromatin regulatory pathways. For instance, nucleosome remodelers and histone deacetylases—including esBAF^74,99^, NuRD^100^, INO80^101^, and ACF^102^—have been shown to cooperate with PRC2 to stabilize repression. Crm1 could potentially coordinate one or more of these complexes at select PRC2 sites, thereby integrating multiple layers of epigenetic regulation. Further investigation of these interactions may reveal how chromatin-associated factors cooperate to shape the response to extracellular signals.

### Crm1 chromatin association is distinct from its canonical nuclear export function

Although Crm1 was originally identified for its essential role in maintaining higher-order chromosome structure^42^, it has been studied primarily for its role in nuclear export, regulating the nucleo-cytoplasmic localization of over a thousand proteins^36^, including TFs, cell cycle regulators, and tumor suppressors. Our findings extend Crm1’s functional repertoire by identifying a chromatin-associated role in promoting PRC2-mediated repression in ESCs.

Notably, this function depends on Crm1’s C-terminal extension, which is required for efficient chromatin association and association with PRC2 (**Fig. 7f-h**, **8a-c, Extended Data Fig. 7b-d)** but is dispensable for nuclear export (**Fig. 7b-e**). This separation-of-function phenotype allowed us to selectively investigate Crm1’s chromatin-associated function without the confounding effects of impaired nuclear export, cytotoxicity, or reduced Crm1 expression that can accompany pharmacological inhibition^49,52,81,82^.

These findings also provide insight into how this region contributes to Crm1 function. Although deletion of the C-terminal extension has been shown to increase the biochemical affinity of CRM1 for NES-containing cargoes^86,88^, whether this increased affinity translates into enhanced nuclear export activity in vivo is less clear. In our system, Crm1ΔC-term-HA retains nuclear export activity comparable to that of the Crm1-HA control, despite its markedly reduced chromatin association. These findings suggest that the contribution of the C-terminal extension to chromatin association is separable from its effects on NES-cargo affinity. The requirement for a functional NES-binding groove, together with the chromatin defect of the *Crm1*ΔC-term-HA mutant, raises the possibility that the C-terminal extension helps maintain a chromatin-competent Crm1 conformation or regulates an interaction surface required for productive chromatin association. Whether the C-terminal extension directly participates in chromatin engagement or acts through associated proteins remains to be determined.

### Context-dependent chromatin functions of Crm1

In ESCs, Crm1’s chromatin association appears largely independent of nucleoporin-associated genomic regions and LADs (**Fig. 2i,j and Extended Data Fig. 2d,e**). This differs from findings in yeast, where Crm1 co-localizes with Nups at the nuclear periphery and helps tether TF-bound enhancers and promoters to the NPCs, thereby promoting nascent transcription^45^. In that system, Crm1 recruitment requires the DNA-binding TF Gcn4, which is itself further stabilized on chromatin by Crm1. In human acute T-cell leukemia cells, Crm1 has also been reported to co-localize with TFs such as NFAT and Runx3 at active, H3K27ac-enriched enhancers and promoters, where it appears to promote gene expression^49^; whether these interactions occur at the nuclear periphery or within the nucleoplasm was not examined.

Despite these differences in genomic context and transcriptional output, an intact NES-binding groove appears to be required for Crm1 chromatin association across these systems. In yeast, LMB treatment globally reduces Crm1 chromatin association^45^, consistent with our finding that LMB treatment and mutation of key residues in the NES-binding groove impair Crm1 recruitment to chromatin (**Fig. 2g**). Together, these observations suggest that Crm1 functions as a context-dependent chromatin-associated scaffold, with its genomic localization and regulatory output shaped by cellular context and associated factors. In ESCs, Crm1 is associated with PRC2-mediated repression, whereas in other systems it has been linked to transcriptional activation. Identifying the cofactors that recruit Crm1 in different contexts will help clarify how its chromatin-associated functions contribute to distinct gene-regulatory programs.

### Implications for development and disease

Our finding that Crm1 functions as a MAPK/ERK-dependent chromatin scaffold has implications for both development and disease. During development, Crm1 may help ensure that transient signaling cues are faithfully translated into stable transcriptional programs, a fundamental requirement for robust lineage specification. Disruption of this chromatin-associated scaffolding could compromise differentiation fidelity, potentially contributing to developmental disorders or stem cell dysfunction. Because whole-body Crm1 knockout is embryonic lethal, reflecting its essential role in nuclear export, conditional knockout models will be necessary to assess the *in vivo* relevance of its chromatin-associated function.

In cancer, where Crm1 is a validated therapeutic target^37,38^ and PRC2 misregulation is frequently implicated in oncogenesis^22,24–26^, our findings raise important considerations. LMB and clinically advanced SINE compounds^37,38^ inhibit nuclear export by blocking access to the NES-binding site, but may also disrupt Crm1 chromatin association, potentially altering PRC2 targeting and causing unintended epigenetic consequences. Small molecules that selectively inhibit Crm1’s nuclear export function without affecting its chromatin-associated activity could therefore offer more precise therapeutic strategies. Conversely, selectively modulating Crm1’s chromatin-associated function^103^ without impairing nuclear export could provide an approach to modulating PRC2 targeting in disease contexts. Furthermore, given Crm1’s responsiveness to MAPK/ERK signaling, tumors with hyperactive MAPK signaling^15–17^ could potentially exploit the MAPK–Crm1–PRC2 axis to reinforce PRC2-mediated repression of tumor suppressor or differentiation genes, a possibility that warrants further investigation.

### Outstanding questions and future directions

Several questions remain regarding the broader relevance and molecular mechanisms of Crm1-dependent chromatin regulation. First, although we establish Crm1’s role in PRC2-mediated repression of developmental genes during ESC-to-EpiLC differentiation, which models the pre- to post-implantation epiblast transition, it remains unclear whether similar mechanisms operate in other cell types or developmental stages. Extending these studies to adult stem and progenitor cells, as well as cancer models with dysregulated MAPK/ERK signaling, will help define the contexts in which this pathway operates.

The preferential regulation of PRC2 nucleation versus spreading sites raises the possibility that Crm1 influences higher-order chromatin architecture, an idea that merits further investigation. Recent studies in leukemia cells have identified CRM1 within phase-separated nuclear bodies containing transcriptional activators^47,48^. Whether Crm1 associates with similar compartments in ESCs, potentially containing MAPK, PRC2, and other repressors, and whether these structures contribute to chromatin regulation and 3D genome organization remain open questions. At the molecular level, structural studies of Crm1 in complex with PRC2 and Erk2 could help define the interactions underlying their association. It also remains unclear whether Erk2 recruits Crm1 directly or indirectly. The requirement for an intact NES-binding groove raises the possibility that an NES-containing intermediary factor contributes to Crm1 recruitment; identifying such cofactors will be important for understanding this mechanism. Finally, testing selective perturbations of Crm1’s chromatin-associated and nuclear export functions in cancer models will help establish the therapeutic relevance of these distinct activities.

In summary, we identify a noncanonical, MAPK/ERK-dependent, chromatin-associated function for Crm1 that promotes PRC2-mediated repression of developmental genes in ESCs. This function depends on Crm1’s C-terminal extension, is distinct from its nuclear export role, and contributes to the fidelity of PRC2 targeting and H3K27me3 deposition during ESC differentiation. Our findings identify Crm1 as a link between MAPK/ERK signaling and PRC2-mediated chromatin regulation, revealing an additional mechanism through which signaling influences epigenetic control of cell-fate transitions.

## METHODS

### Mouse ESC Culture, RNAi, and EpiLC Induction

Mouse ESCs (E14Tg2a, ATCC) were maintained on gelatin-coated plates in the ESGRO complete plus clonal grade medium (EMD Millipore), as previously described^71,104^. For experiments, ESCs were cultured on gelatin-coated plates in conventional serum-containing (M15) medium for 48 hours prior to harvesting. The M15 medium consisted of DMEM (Thermo Fisher) supplemented with 15% FBS, 10 µM 2-mercaptoethanol, 0.1 mM nonessential amino acids (Thermo Fisher), 1x EmbryoMax nucleosides (EMD Millipore), and 1 U/mL ESGRO mLIF (EMD Millipore). ESCs were transfected with siRNAs at 50 nM using lipofectamine 2000 (Invitrogen) at day 0 and collected after 96 h. Gene-specific siRNAs used: *Erk1* (Qiagen, Cat# SI02714894), non-targeting control (Dharmacon, Cat# D-001810-02-50).

EpiLC induction was performed as previously described^76,105^. ESCs were cultured in serum free N2B27-based medium, supplemented with 2i (MEK inhibitor PD0325901, 1.0 μM and Gsk3b inhibitor CHIR99021, 3.0 μM) and LIF (1000 U/mL) on tissue culture plates coated with poly L-ornithine and laminin. After adaptation for a minimum of four passages in 2i+LIF medium, ESCs were plated onto dishes coated with human plasma fibronectin (5 µg/mL) and cultured in N2B27 medium supplemented with activin A (20 ng/mL), bFGF (12 ng/mL), and KSR (1%).

To inhibit Crm1 activity, equal concentrations of Leptomycin B (LMB; Sigma Aldrich or Cayman Chemical) or mock control (MeOH or EtOH, respectively) were added to the culture medium.

### CRISPR Cell Line Generation and Selection

The Crm1-HA (Crm1-3xHA) and Crm1ΔC-term-HA (Crm1ΔC-term-3xHA) ESCs were generated by CRISPR-mediated genome editing. Briefly, single-guide RNAs (sgRNAs) targeting the desired genomic loci were cloned into the pX330 vector (Addgene #42230). Single-stranded oligodeoxynucleotide (ssODN) donor templates for homology-directed repair were synthesized by IDT. sgRNAs and ssODN templates were co-transfected into ESCs using Lipofectamine 2000 (Thermo Fisher). Cells were selected with neomycin and blasticidin to enrich for homozygous insertions. Correctly targeted clones were further screened with PCR genotyping and confirmed with secondary assays. See **Supplementary Table 5** for the guide RNAs and CRISPR screen primers used and **Supplementary Table 6** for the additional details on the list of reagents used.

### Chromatin Immunoprecipitation (ChIP)

Mouse ESCs (1x10^7^) were cross-linked with 1% formaldehyde in DMEM for 8 min, and the reaction was quenched by the addition of glycine at a final concentration of 125 mM for 8 min. Cells were washed twice with PBS, and resuspended in 1 mL of lysis buffer A (50 mM HEPES pH 7.5; 140 mM NaCl; 1 mM EDTA; 10% glycerol; 0.5% IGEPAL CA-630; 0.25% Triton X-100; 1x Complete protease inhibitor mixture). After 10 min on ice, the cells were pelleted and resuspended in 1 mL of lysis buffer B (10 mM Tris-HCl pH 8.0; 200 mM NaCl; 1 mM EDTA; 0.5 mM EGTA; 1x protease inhibitors). After 10 min on ice, cells were sonicated in lysis buffer C (10 mM Tris-HCl pH 8.0; 100 mM NaCl; 1 mM EDTA; 0.5 mM EGTA; 0.1% sodium deoxycholate; 0.5% N-lauroylsarcosine; 1x protease inhibitors) using Covaris S220 Focused-Ultrasonicator for 8 to 10 min to obtain ∼200–500 bp fragments. Cell debris were pre-cleared by centrifugation at 14,000 rpm for 12 min, and chromatin was diluted in cold mild lysis buffer (20 mM Tris pH 7.5, 137 mM NaCl, 2 mM EDTA, 1% Triton-X) and incubated with antibodies overnight at 4 °C. Protein A/G-conjugated magnetic beads (Thermo Fisher) were added the next day for 2 hours. Subsequent washing and reverse cross-linking were performed as previously described^106^.

Chromatin-immunoprecipitated DNA was subjected to quantitative PCR analysis and/or library construction for sequencing. For ChIP-qPCR, ChIP enrichment for a primer set was evaluated as a percentage of input and normalized to a negative primer set. See **Supplementary Table 5** for the list of primers used in ChIP-qPCR analysis and **Supplementary Table 6** for the additional details on the list of antibodies and reagents used.

### Sequential ChIP (ChIP-Re-ChIP)

Sequential ChIP (ChIP-Re-ChIP) was performed as previously described^107^. Briefly, chromatin was prepared as described above for ChIP and after addition of the first antibody and the corresponding washes, anti-mouse or anti-rabbit magnetic beads were resuspended in 75 µL TE/10 mM DTT. Samples were diluted 20x with dilution buffer (1% Triton-X, 2 mM EDTA, 20 mM Tris-HCl pH 8, 150 mM NaCl) and the second appropriate antibody was added to each reaction. Beads were then washed, reverse crosslinked, and DNA purified for subsequent qPCR analysis. See **Supplementary Table 5** for the list of primers used in ChIP-qPCR analysis and **Supplementary Table 6** for the additional details on the list of antibodies and reagents used.

### Co-Immunoprecipitation

ESCs were collected, washed 1x with PBS, and resuspended with Gough buffer (50 µL/2.5x10^6^ cells; 10 mM Tris-HCl pH 8, 0.15 M NaCl, 1.5 mM MgCl2, 0.65% NP40, HALT protease and phosphatase inhibitors) on ice for 12 min. Cells were centrifuged at 12,000 rpm for 2 min at 4 °C, and the supernatant (soluble fraction) was removed and stored on ice. The pellet was resuspended in Lysis Buffer C (15 µL/2.5x106 cells; 20 mM HEPES pH 7.9, 25% glycerol, 0.4M NaCl, 1.5 mM MgCl2, 0.2 mM EDTA, HALT protease and phosphatase inhibitors) on ice for 2 h with agitation every 15 min. Samples were centrifuged at 12,000 rpm for 10 min, and supernatant (nuclear extract) was collected. Soluble and/or nuclear extracts were diluted in 135 mM NaCl buffer (20 mM Tris pH 8, 1% glycerol, 135 mM NaCl, 0.5% IGEPAL CA-630) to equal 1 mL/IP (15–20 x 10^6^ cells). Appropriate antibodies were added overnight at 4 °C. Anti-mouse or anti-rabbit-conjugated magnetic beads (Thermo Fisher) were added the next day for 4 h. Beads were subsequently washed 3x with 135 mM NaCl buffer, followed by Western blot. See **Supplementary Table 6** for the additional details on the list of reagents used.

### Recombinant DNA and Transfections

The cDNA of human *CRM1* (NCBI Reference Sequence: NM_003400.4; gift from Dan Wechsler) and *eGFP* were cloned into the pENTR plasmid by PCR amplification with the appropriate Gateway attB sites, as described previously^108^. Point mutations were introduced into the *CRM1* coding sequence by site-directed mutagenesis using the QuikChangeII kit (Agilent) and were confirmed by Sanger sequencing. The CRM1ΔC-term mutant was generated using primers designed to exclude the C-terminal 43 amino acids of CRM1 (truncating CRM1 following residue 1028; RefSeq Accession NP_003391.1). The plasmid-based modular vector platform (pMPV) was used to generate expression plasmids in the pEF-DEST51 backbone, fusing CRM1, CRM1 mutants, and eGFP to a 3xHA tag. Mouse ESCs were transiently transfected with expression plasmids with Lipofectamine 2000. See **Supplementary Table 5** for the list of primers used in site-directed mutagenesis and **Supplementary Table 6** for the additional details on the list of reagents used.

### EMSA

EMSAs were performed as described previously^109^. Briefly, mouse ESCs were cultured for at least 48 hours in M15 medium. Cells were collected, washed 1x with PBS, and resuspended with Gough buffer (50 µL/2.5x10^6^ cells; 10 mM Tris-HCl pH 8, 0.15 M NaCl, 1.5 mM MgCl2, 0.65% NP40, HALT protease and phosphatase inhibitors) on ice for 12 min. Cells were centrifuged at 12,000 rpm for 2 min at 4 °C, and the supernatant (cytoplasmic fraction) was removed. The pellet was resuspended in Lysis Buffer C (15 µL/2.5x106 cells; 20 mM HEPES pH 7.9, 25% glycerol, 0.4M NaCl, 1.5 mM MgCl2, 0.2 mM EDTA, HALT protease and phosphatase inhibitors) on ice for 2 h with agitation every 15 min. Samples were centrifuged at 12,000 rpm for 10 min, and supernatant (nuclear extract) was collected. Buffer D (35 µL/2.5x10^6^ cells; 20 mM HEPES pH 7.9, 20% glycerol, 50 mM KCl, 0.2 M EDTA) was added to stabilize nuclear proteins. Fluorophore-conjugated complementary oligonucleotides for the *Pou3f2* binding site^72^ were synthesized (**Supplementary Table 5**). dsDNA probes were incubated with nuclear extracts, resolved by native polyacrylamide gel electrophoresis, and visualized with an Odyssey imaging system. A 100- to 300-fold excess of unlabeled probe (wild-type or mutant) was used in the competition assays. For supershift assays, 1 µg of IgG or Crm1 antibody was added per EMSA lane. See **Supplementary Table 6** for the additional details on the list of reagents used.

### Nuclear Export Assay and Imaging

Nuclear export assays were performed as described previously^110^. Briefly, HEK293T cells were transfected with expression plasmids containing HA-2xNLS-GFP-NES ± full-length CRM1-HA, CRM1ΔC-term-HA, or CRM1-K568A-HA using Lipofectamine 2000. After 48h, the cells were imaged by confocal microscopy (Zeiss LSM 780 confocal microscope). Nuclear and/or cytoplasmic fluorescence was quantified in individual cells (at least 100 cells counted per experiment). Data were combined from 3 separate experiments. See **Supplementary Table 6** for the additional details on the list of reagents used.

### Immunofluorescence

Mouse ESCs were grown on gelatin-coated glass coverslips and stained with anti-MEK1 or anti-HA antibodies for 1 hr at 37°C, followed by washing in PBS. The coverslips were then treated with secondary antibody (Alexa 594; Invitrogen) for 1 hr at 37°C. Nuclei were stained with DAPI for 10 min. The slides were then washed extensively in PBS and mounted using Prolong gold anti-fade (Invitrogen). Specimens were viewed using a Zeiss LSM 780 confocal microscope. See **Supplementary Table 6** for the additional details on the list of reagents used.

### RNA-Seq

Total RNA was extracted from cells using QIAzol lysis reagent (Qiagen). The samples were then treated with DNase I, Amplification grade (Invitrogen), and stranded libraries were prepared using the TruSeq stranded RNA kit (Illumina, 20020598) with RiboZero depletion (Gold kit; Illumina, MRZG12324) and sequenced on an Illumina NovaSeq 6000 sequencing system.

### Quantitative RT-PCR

Quantitative RT-PCR was performed as previously described^71^. Briefly, total RNA were prepared from cells using QIAzol lysis reagent (Qiagen), and cDNAs were generated using the iScript kit (Bio-Rad) according to the manufacturer’s instructions. Quantitative PCRs were performed on the Bio-Rad CFX-96 or CFX-384 Real-Time PCR System using the Bio-Rad SsoFast EvaGreen supermix. Three or more biological replicates were performed for each experiment. Data are normalized to *Actin* and/or *GAPDH* expression, and plotted as mean ± S.E.M. See **Supplementary Table 5** for the list of primers used in RT-qPCR analysis.

### Western Blot

Cell lysates were boiled with SDS-PAGE sample buffer, loaded onto NuPAGE gel, and transferred to 0.22 μm PVDF membranes. The membranes were pre-wet in 100% methanol and rinsed with ultrapure water before being washed for 5 min in 1x PBS. The membranes were then blocked with Odyssey blocking buffer for 1 h at room temperature with gentle shaking. Each membrane was treated with appropriate primary and secondary (IRDye) antibodies. The membranes were then washed in PBS + 0.1% Tween 20, rinsed with PBS, and scanned and quantified on an Odyssey imaging system. See **Supplementary Table 6** for the additional details on the list of antibodies and reagents used.

### ChIP-Seq Data Analysis

ChIP-Seq datasets generated for this study, as well as those from published studies, were processed uniformly by mapping sequenced reads to the mouse (mm9) reference genome using Bowtie^111^. Publicly available ChIP-seq datasets used in this analysis are listed in the Key Resources Table. Only those reads that mapped to unique genomic regions with at most two/three mismatches were retained for downstream analysis (bowtie -m 1 -v 3 -p 3 --chunkmbs 256 mm9).

For visualization on the UCSC Genome Browser and generation of screenshots, Bowtie alignment files were processed using custom scripts to generate BigWig files by binning mapped reads into 50 bp genomic intervals and normalizing to reads per million (RPM) mapped reads. ChIP-seq read-density plots were generated by calculating the average read density, normalized to reads per kilobase per million (RPKM) mapped reads, in non-overlapping 100-bp windows spanning ± *N* kb centered on sites of interest. Heatmap data were generated using the same windowing and normalization strategy, with the top-to-bottom ordering of sites preserved for each figure (**Fig. 2b, 5b, 8c, 8e and Extended Data Fig. 1d**, **3b, 5a**). For visualization purposes, to prevent the undue influence of outliers on the color spectrum of the heatmaps, the maximum signal was set to the RPM value at the 98th percentile, with any higher values capped at this threshold. The gene expression heatmap (**Fig. 9d**) was row-normalized, displaying gene expression as Z-scores to reflect relative expression levels. All heatmaps and read-density plots were generated using custom R scripts, as previously described^112^.

To infer Crm1 binding sites, aligned reads were processed using SISSRs^113^ (-a -p 0.05). Inferred sites were extended by 100 bp on either side, and overlapping sites were merged. Genome-wide distribution of binding sites was determined with reference to RefSeq gene annotations. Erk2 and PRC2 binding sites were inferred from publicly available ChIP-seq datasets for Erk2^72^ and Jarid2^66^, downloaded from NCBI GEO portal, and processed using the same pipeline.

Nup153 and LAD (Lamin B1) binding sites inferred from DamID experiments were taken directly from published studies^60,61^. Genomic coordinates for PRC2 nucleation and spreading sites, as reported in Oksuz et al^80^., were obtained from the authors and converted from mm10 to mm9 assembly using the liftover tool^114^.

Binding sites for two proteins/complexes were considered colocalized if they were within 200 bp of each other. Pairwise correlations between ChIP-Seq signals of various transcription regulators and histone modifications within ±1 kb of Crm1 binding site centers were calculated using the Spearman correlation coefficient in R.

### Motif Analysis

DNA sequences of Crm1 binding sites were retrieved from the reference genome and subjected to *de novo* motif analysis using MEME^115^ with the zoops (zero or one motif occurrence per sequence) option.

### Functional Enrichment Analysis

Genes associated with high-confidence Crm1 binding sites were compared against the manually curated list of transcription factors^116^ to identify those that encode DNA-binding TFs. Functional annotation, Gene Ontology (GO), and KEGG pathway analyses were performed using DAVID^117^ (https://davidbioinformatics.nih.gov/).

### RNA-Seq Data Analysis

Paired-end 76 bp RNA-seq reads were mapped to the mouse genome (mm9) using STAR^118^, allowing up to three mismatches and retaining only reads that mapped to unique genomic locations. Published RNA-seq time-course datasets for mouse ESC-to-EpiLC differentiation^7^ were obtained from NCBI Gene Expression Omnibus (GEO) portal and processed using the same pipeline for consistency.

Gene-level read counts were obtained from the aligned reads and analyzed using the edgeR package^119^. Raw counts were normalized using the trimmed mean of M-values (TMM) method to account for differences in library size and composition. Differential gene expression between the indicated cell types or time points was assessed using edgeR, with multiple-testing correction applied to obtain false discovery rates (FDRs). Genes with an FDR-adjusted *P* value (q-value) below 0.05 were considered differentially expressed.

For PCA and heatmap analyses integrating the ES-to-EpiLC reference and Crm1 C-terminal extension mutant RNA-seq datasets (**Fig. 9d,g**), count matrices were merged based on common gene identifiers, with gene order matched between datasets before merging. Counts were TMM-normalized using edgeR and transformed to log_2_ counts per million (logCPM), using a prior count of 5. Batch effects between the two datasets were corrected using the *removeBatchEffect* function in the limma package. Genes with a mean batch-corrected expression level below 2 logCPM were excluded, and the coefficient of variation (CoV; standard deviation divided by the mean) was calculated across samples. The 1,000 genes with the highest CoV were selected for PCA, which was performed using the *prcomp* function in R.

### Data Availability

ChIP-Seq and RNA-Seq data reported in this paper have been deposited to Gene Expression Omnibus (GEO) under accession numbers GSE314586 and GSE314588. Reviewers may access these datasets using the secure token: ijcdukgupruhhmd

## ACKNOWLEDGMENTS

We thank members of the Jothi Lab for their insightful discussions and comments. We are grateful to Joseph Rodriguez and Jason Watts for their critical feedback on the manuscript. We also acknowledge the expert technical assistance provided by the NIEHS Epigenomics and DNA Sequencing Core Facility for high throughput sequencing, and by the NIEHS Fluorescence Microscopy and Imaging Center with image acquisition and data analysis.

## FUNDING

This work was supported by the Intramural Research Program of the NIH, National Institute of Environmental Health Sciences (1ZIAES102625 to R.J., 1Z01ES102765 to R.S.W., 1ZIAAES101965 to P.A.W., and 1ZIAES102745 to G.H.). The contributions of the NIH author(s) are considered Works of the United States Government. The findings and conclusions presented in this paper are those of the author(s) and do not necessarily reflect the views of the NIH or the U.S. Department of Health and Human Services.

## AUTHOR CONTRIBUTIONS

A.E.C. and R.J. conceived the study and designed the experiments; A.E.C. performed the experiments, with contributions from J.K., A.P., S.C., J.H., and R.S.W.; D.K. conducted the bioinformatics analyses, with contributions from P.Y. and R.J.; A.E.C., D.K., and R.J. interpreted the data, with contributions from J.K., A.P., S.C., J.H., P.A.W., G.H., and P.Y.; A.E.C., D.K., and R.J. wrote the manuscript, with input from all authors.

## DECLARATION OF INTERESTS

The authors declare no competing financial interests.

---

**Extended Data Fig. 1.**
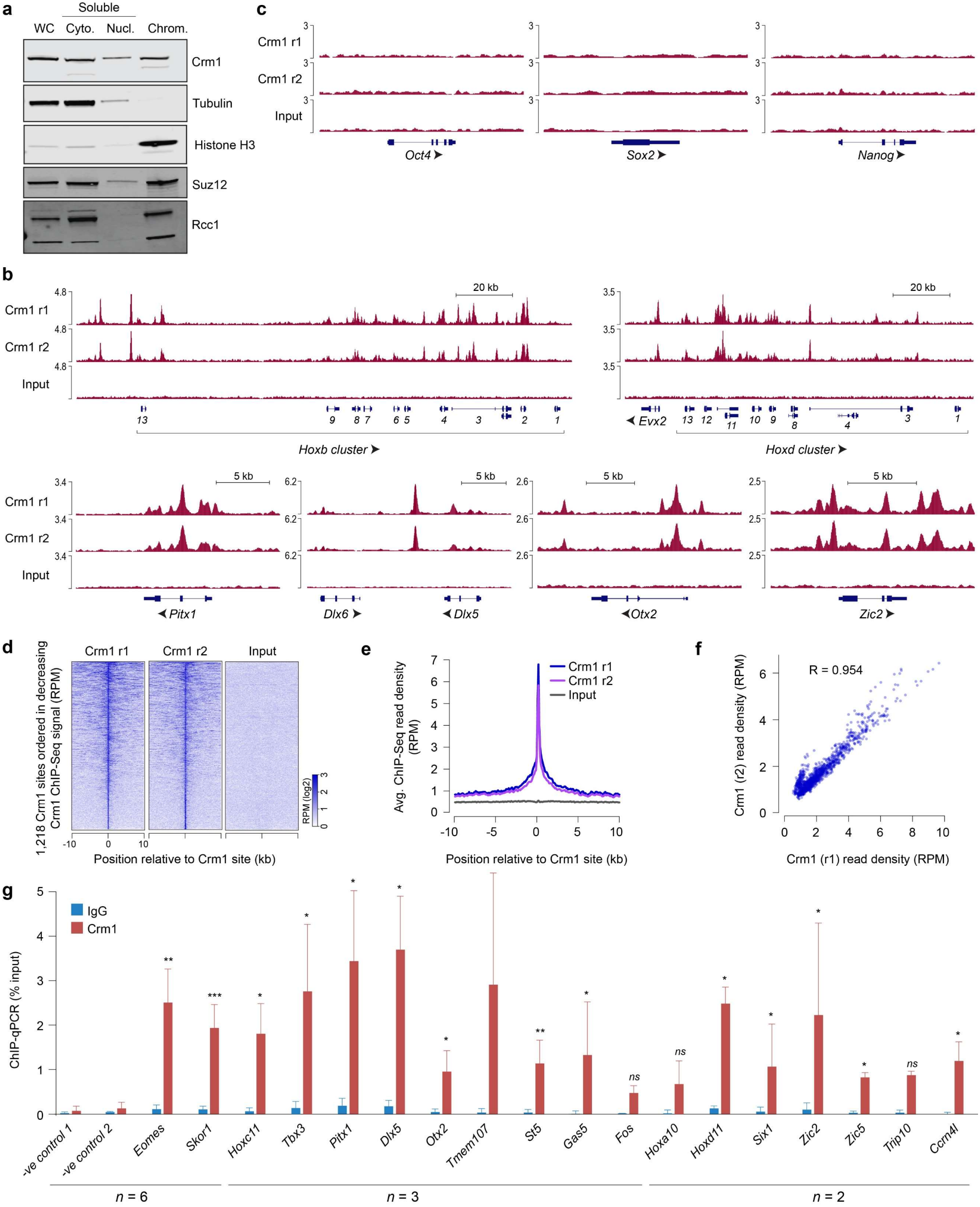
Crm1 binds to genes encoding master regulators of embryonic development in mouse ESCs. **a,** Western blot analysis of various subcellular fractions of mouse ESCs. WC, whole cell; Cyto., cytoplasmic fraction; Nucl., nuclear fraction; Chrom., chromatin-enriched fraction. **b,** Genome browser tracks showing Crm1 occupancy, determined using ChIP-Seq, at select developmental genes in mouse ESCs. Tracks Crm1 r1 and Crm1 r2 represent biological replicates. ChIP-Seq signals are sequence-depth normalized (reads per million mapped reads, RPM). **c,** Same as in (b), but at pluripotency genes *Oct4*, *Sox2*, and *Nanog*. **d,** Heatmaps of Crm1 ChIP-Seq signal (RPM) at Crm1 binding sites. Sites are ordered (top to bottom) in decreasing Crm1 ChIP-Seq signal in replicate r1. **e,** Average Crm1 ChIP-Seq signal (RPM) at Crm1 binding sites. **f,** Scatter plot of Crm1 ChIP-Seq signal (RPM) at Crm1 binding sites from biological replicates r1 and r2. **g,** ChIP-qPCR analysis of Crm1 or IgG at a selected set of Crm1-bound developmental genes in mouse ESCs. Error bars represent SEM of *n* = 2 to 6 biological replicates. Statistical significance was determined by two-tailed paired Student’s *t*-tests on log_2_-transformed % Input values (testing log_2_ fold enrichment over matched IgG), followed by Benjamini–Hochberg FDR correction across the 18 target loci (*Adjusted p < 0.05, **Adjusted p < 0.01, ***Adjusted p < 0.001).

**Extended Data Fig. 2.**
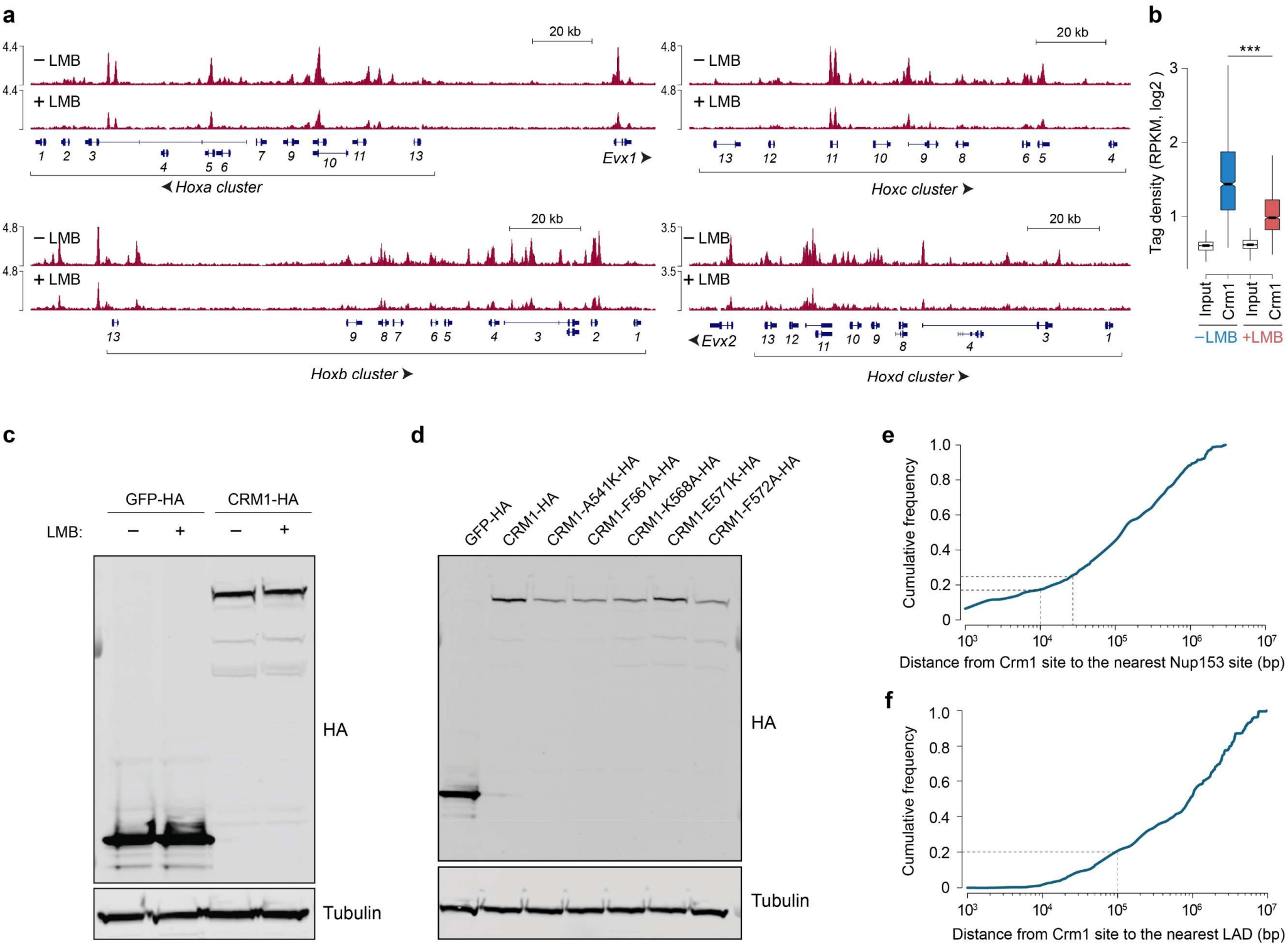
Chromatin association of Crm1 is dependent on its NES-binding groove. **a,** Genome browser tracks showing Crm1 ChIP-Seq signal (RPM) at *Hox* loci in untreated or LMB-treated mouse ESCs. LMB, leptomycin B. **b,** Boxplot of distribution of Crm1 ChIP-Seq signal (RPKM) across Crm1 binding regions in untreated or LMB-treated mouse ESCs. Regions are centered on the Crm1-binding site midpoint and span ±2 kb. Corresponding Input signal distributions are also shown. ***p = 1.1 x 10^-119^ (two-tailed Wilcoxon rank-sum test). **c,** Western blot analysis of HA in mouse ESCs expressing exogenous GFP-HA or human CRM1-HA, treated without/with LMB (10nM; 4 h). **d,** Western blot analysis of HA in mouse ESCs expressing exogenous GFP-HA or human CRM1-HA without/with point mutations. **e,** Cumulative frequency distribution of distances between Crm1 binding sites and the nearest Nup153 binding site. **f,** Cumulative frequency distribution of distances between Crm1 binding sites and the nearest lamina-associated domain (LAD) border.

**Extended Data Fig. 3.**
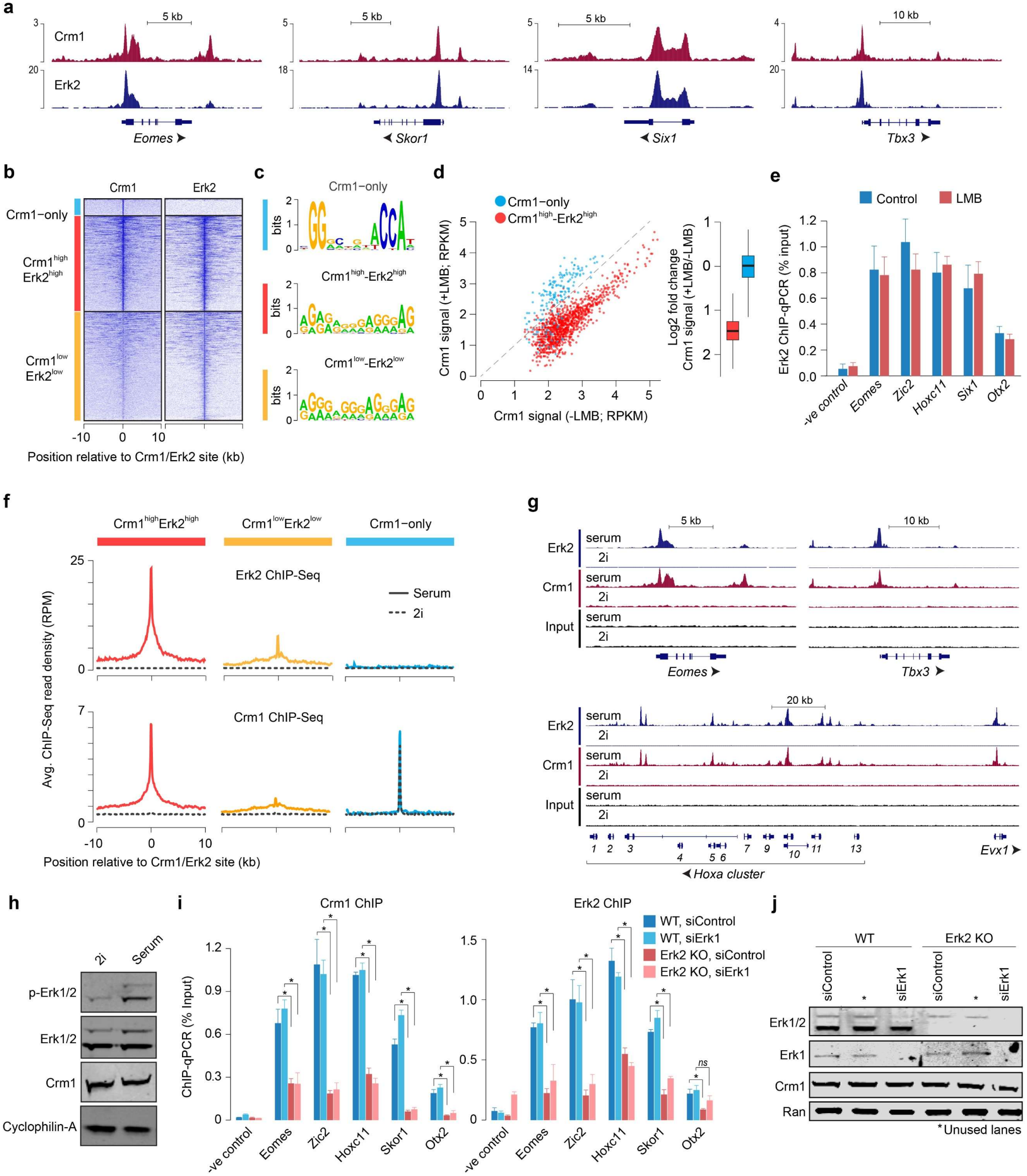
Crm1 co-localizes with Erk2 on chromatin in a MAPK/ERK signaling-dependent manner. **a,** Genome browser tracks showing ChIP-Seq signals (RPM) for Crm1 and Erk2 at select genes in mouse ESCs. **b,** Heatmaps of ChIP-Seq signals (RPM) for Crm1 and Erk2 at Crm1 and/or Erk2 binding sites in mouse ESCs. Binding sites were categorized into one of three groups based on the overlap between inferred Crm1 and Erk2 binding, as shown in Fig. 3E**,F**. Sites in the Crm1-only and Crm1^high^Erk2^high^ groups are ordered (top to bottom) in decreasing Erk2 ChIP-Seq signal. **c,** Consensus sequence motif enriched at each of the three groups of binding sites shown in B, as inferred from *de novo* motif analysis. **d,** *Right*: Scatter plot of Crm1 ChIP-Seq signal (RPKM) at Crm1 binding sites in untreated (-LMB) vs. LMB-treated (+LMB) mouse ESCs. RPKM, Reads Per Kilobase of transcript per Million mapped reads. *Left*: Boxplot of distribution of fold change in Crm1 signal in LMB-treated vs untreated cells. **e,** ChIP-qPCR analysis of Erk2 binding in mock- or LMB-treated (20nM; 3 h) mouse ESCs. Error bars represent SEM of three biological replicates. **f,** Average ChIP-Seq signal (RPM) for Erk2 (*top*) and Crm1 (*bottom*) at sites co-localized by Crm1 and Erk2 (*left*, *middle*) or those with only Crm1 occupancy (*right*) in mouse ESCs grown in serum or 2i medium. **g,** Genome browser tracks showing ChIP-Seq signals (RPM) for Crm1 and Erk2 at select genes in mouse ESCs grown in serum or 2i medium. **h,** Western blot analysis of Crm1 and total/phosphorylated forms of Erk1/2 in mouse ESCs grown in conventional serum-containing medium (serum) or serum-free 2i medium containing PD0325901 (MEK inhibitor). **i,** ChIP-qPCR analysis of Crm1 (*left*) or Erk2 (right) in wild-type (WT) or *Erk2*-null mouse ESCs following treatment with control or Erk1-targeting siRNA in serum medium. Error bars represent SEM of three biological replicates. *p < 0.05 (Student’s t-test). **j,** Western blot analysis of Crm1 and Erk1/2 in wild-type (WT) or Erk2-null mouse ESCs following treatment with control or Erk1-targeting siRNA in serum medium.

**Extended Data Fig. 4.**
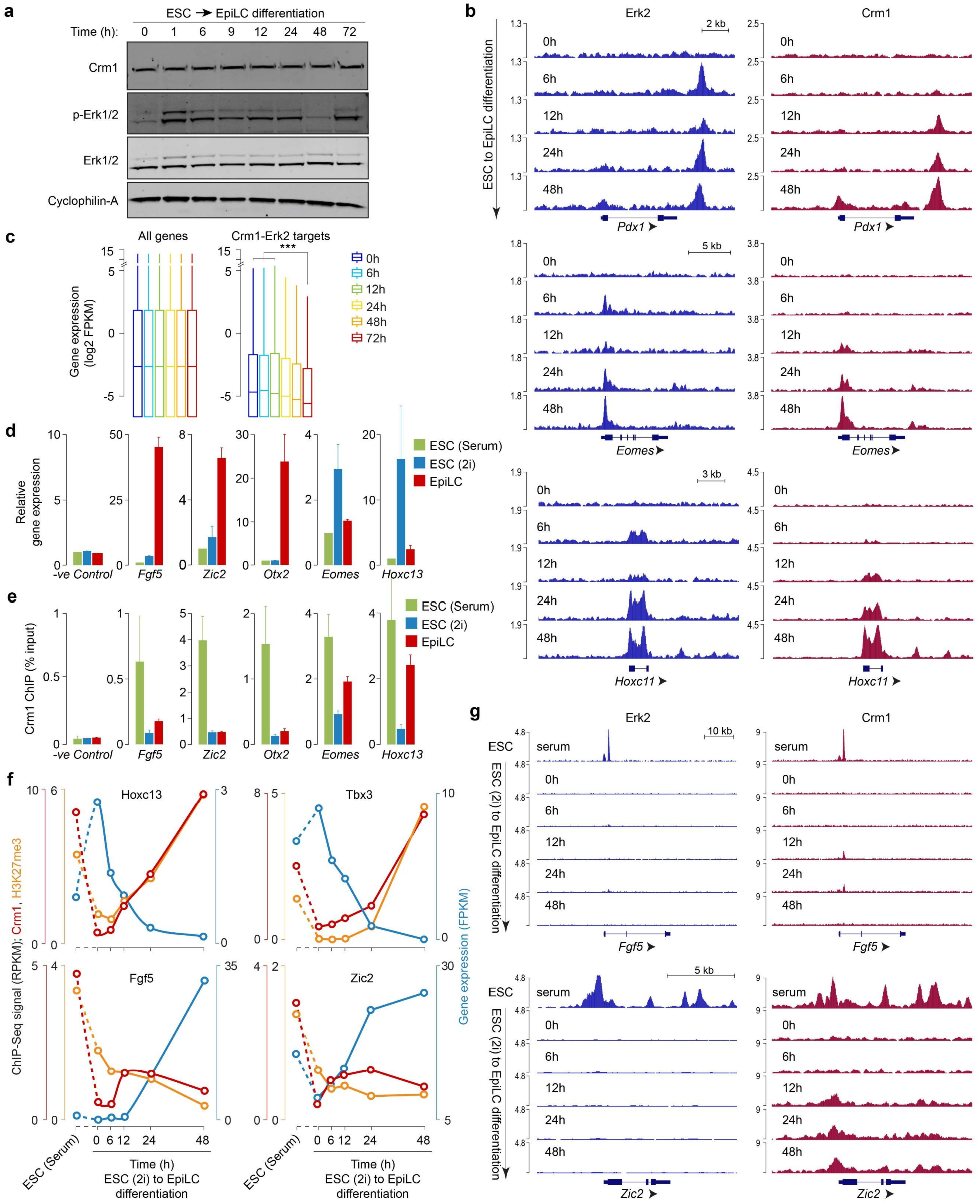
Crm1 binding follows Erk2 binding and is associated with gene repression. **a,** Western blot analysis of Crm1 and total/phosphorylated forms of Erk1/2 at various time-points (0h, 6h, 9h, 12h, 24h, 48h, and 72h) during naïve ESC-to-EpiLC differentiation. **b,** Genome browser tracks showing ChIP-Seq signals (RPM) for Crm1 and Erk2 at various time-points (0h, 6h, 12h, 24h, and 48h) during naïve ESC-to-EpiLC differentiation capturing the temporal dynamics of the onset of Crm1 and Erk2 occupancy at select genes. **c,** Boxplot of distribution of RNA-Seq expression for all genes (*left*) or genes bound by Crm1 and Erk2 (*right*) at various time-points during naïve ESC-to-EpiLC differentiation. FPKM, Fragments Per Kilobase of transcript per Million mapped reads. ***p < 0.001 (two-tailed Wilcoxon rank-sum test). **d,** ChIP-qPCR analysis of Crm1 in mouse ESCs, grown in serum or 2i medium, and EpiLCs. Error bars represent SEM of three biological replicates. **e,** RT-qPCR analysis of relative expression of genes induced (*Fgf5*, *Zic2*, and *Otx2*) or repressed (*Eomes* and *Hoxc11*) during ESC (2i) to EpiLC differentiation. Data normalized to Actin. Error bars represent SEM of three biological replicates. **f,** Temporal dynamics of Crm1 occupancy and H3K27me3 levels at *Hoxc13*, *Tbx3*, *Fgf5*, and *Zic2* loci during ESC-to-EpiLC differentiation and corresponding gene expression changes. Data for serum-grown ESCs is presented for reference. **g,** Genome browser tracks showing ChIP-Seq signals (RPM) for Crm1 and Erk2 at EpiLC genes *Fgf5* and *Zic2* during naïve ESC (0h) to EpiLC (48h) differentiation. Data for serum-grown ESCs is presented for reference.

**Extended Data Fig. 5.**
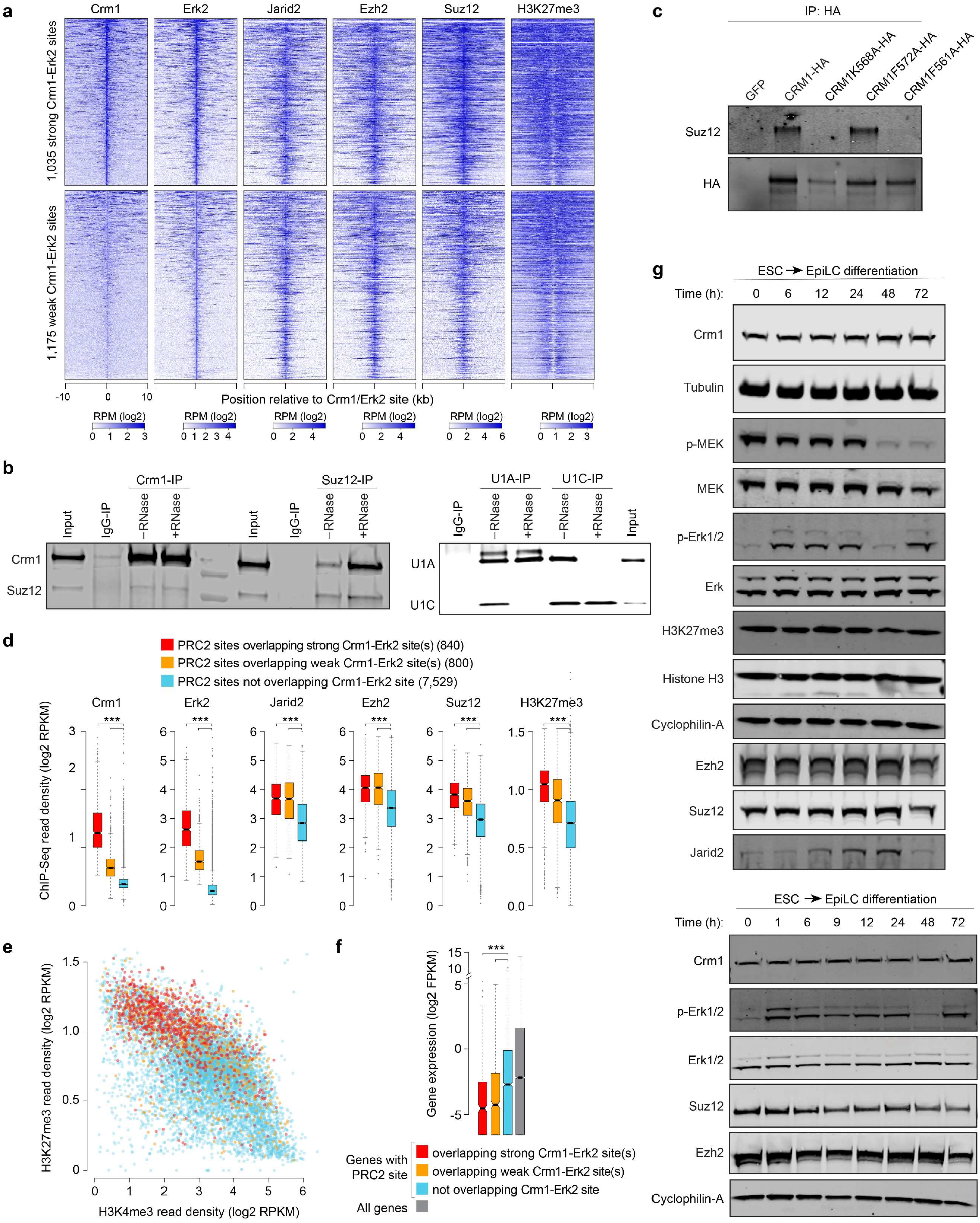
Crm1 co-localizes and associates with PRC2 at PRC2 nucleation sites. **a,** Heatmaps of ChIP-Seq signals (RPM) for Crm1, Erk2, Jarid2, Ezh2, Suz12, and H3K27me3 at strong (top) or weak (bottom) Crm1-Erk2 binding sites in mouse ESCs. Sites are ordered (top to bottom) in decreasing Crm1 ChIP-Seq signal. **b,** *Left*: Western blot analysis of Crm1 and Suz12 in nuclear extracts (input) and anti-Crm1/anti-IgG immunoprecipitated (IP) material from mouse ESCs with or without RNase treatment. *Right*: Western blot analysis of U1A and U1C, components of the U1 small ribonucleoprotein (snRNP) complex, serving as a positive control for RNase treatment. **c,** Western blot analysis of PRC2 subunit Suz12 and HA in anti-HA immunoprecipitated (IP) material from mouse ESCs expressing exogenous human CRM1-HA without/with point mutations. Cells were grown in serum medium. ESCs expressing exogenous GFP were used as a control. **d,** Box plot of distribution of ChIP-Seq signals (RPKM) for Crm1, Erk2, Jarid2, Ezh2, Suz12, and H3K27me3 at PRC2 sites with/without Crm1-Erk2 binding. ***p < 1 x 10^-56^ (two-tailed Wilcoxon rank-sum test). **e,** Scatter plot of ChIP-Seq signals (RPKM) for H3K4me3 and H3K27me3 at PRC2 sites overlapping (or not overlapping) strong/weak Crm1-Erk2 sites. Color scheme same as in (d). **f,** Boxplot of distribution of RNA-Seq expression (FPKM) for all genes (gray) and genes with PRC2 sites overlapping (or not overlapping) strong/weak Crm1-Erk2 sites. ***p < 0.001 (two-tailed Wilcoxon rank-sum test). **g,** Western blot analysis of the indicated proteins at various time-points during naïve ESC-to-EpiLC differentiation.

**Extended Data Fig. 6.**
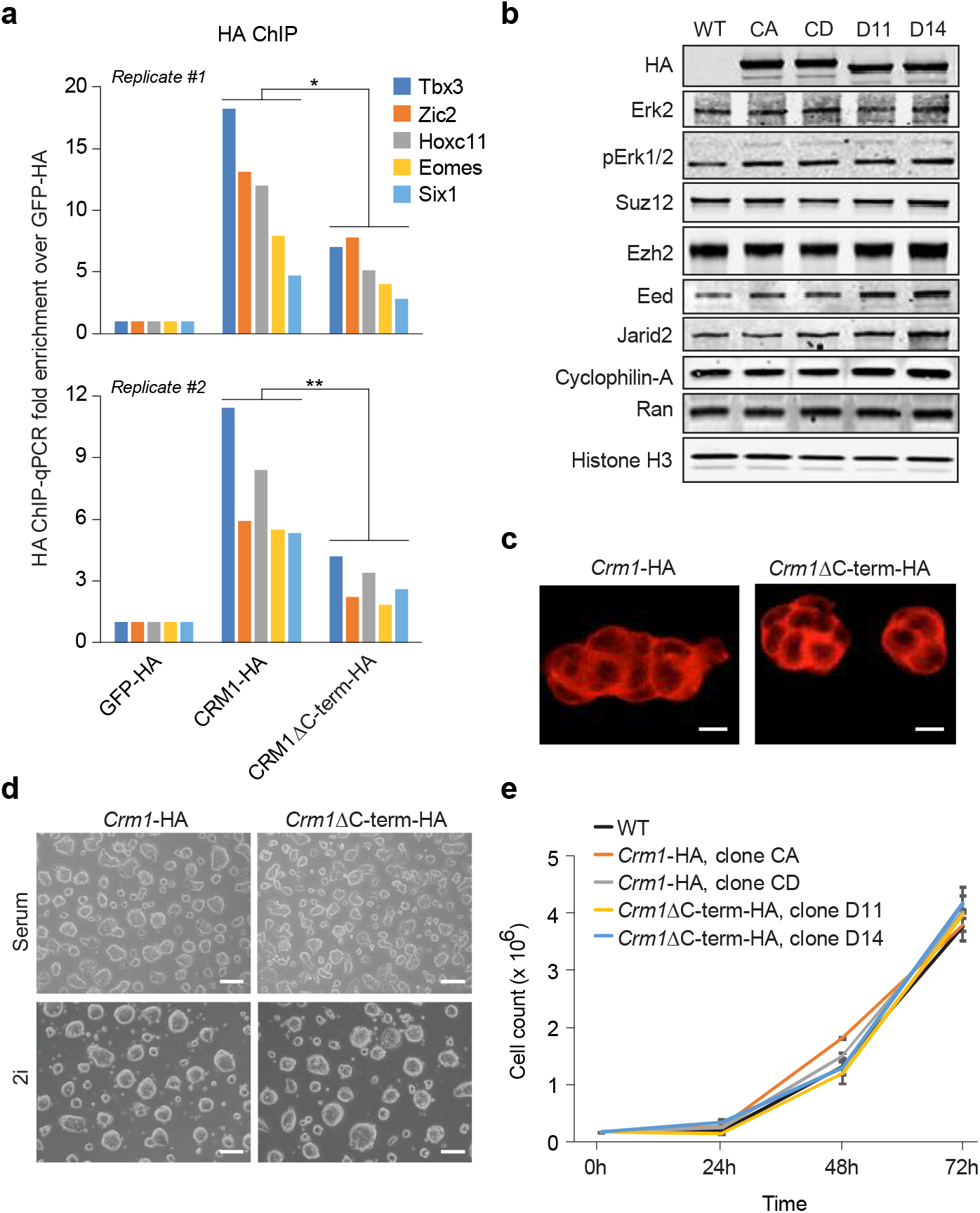
Crm1’s C-terminal extension is required for chromatin association but not nuclear export. **a,** ChIP-qPCR analysis of mouse ESCs (grown in serum medium) expressing exogenous GFP-HA, human CRM1-HA, or CRM1-ΔC-term-HA using an antibody against HA. Data from two biological replicates are shown. *p = 0.021, **p = 0.005 (paired two-tailed Student’s t-test) **b,** Western blot analysis of indicated proteins in ESCs expressing WT Crm1, Crm1-HA (clones CA and CD), or Crm1ΔC-term-HA (clones D11 and D14). **c,** Representative images of immunostaining of MEK1 in ESCs, grown in conventional serum-containing medium, expressing endogenous Crm1-HA or Crm1ΔC-term-HA. **d,** Morphology of ESCs, expressing endogenous full-length Crm1 or truncated Crm1 lacking C-terminal extension (Crm1-HA and Crm1ΔC-term-HA, respectively), grown in conventional serum-containing medium (top) or serum-free 2i medium containing PD0325901 (MEK inhibitor; bottom). Scale bar, 10 µm. **e,** Cell proliferation growth curve. Error bars represent SEM of three biological replicates.

**Extended Data Fig. 7.**
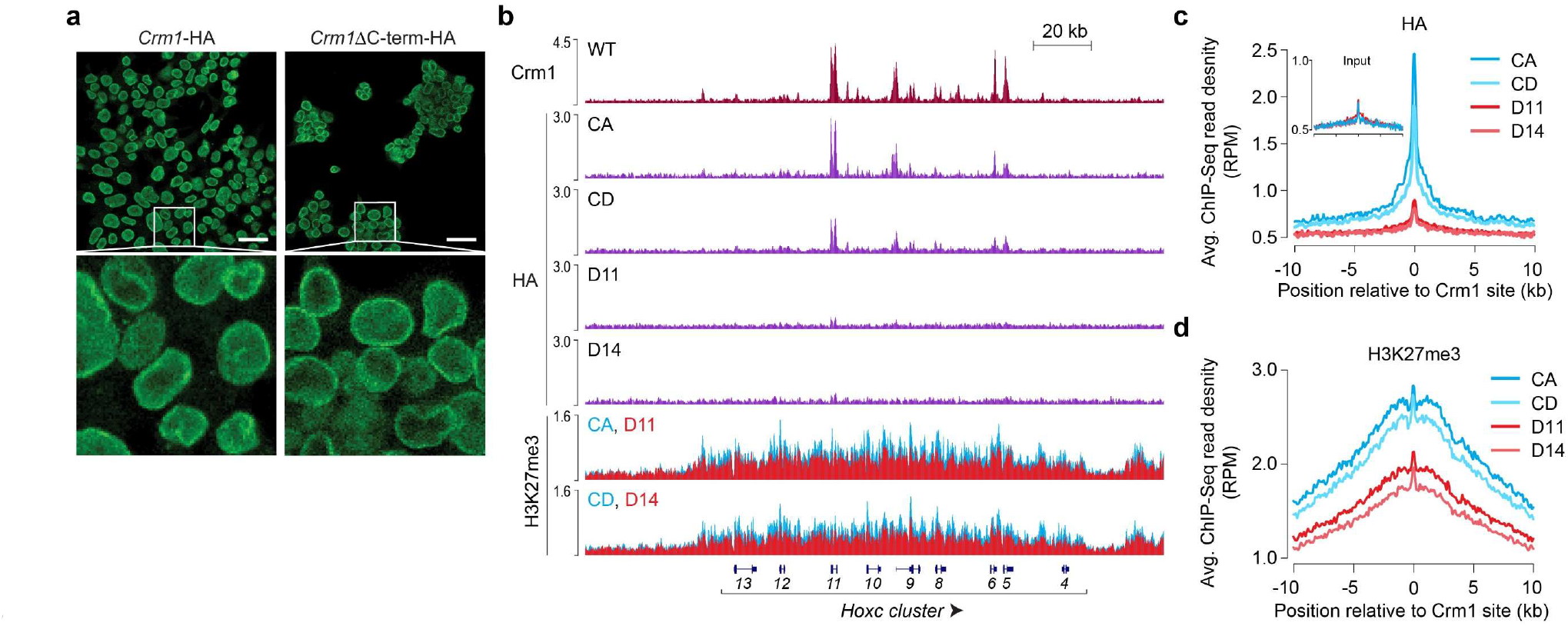
Chromatin-bound Crm1 is required for proper PRC2 activity. **a,** Representative images of immunostaining of HA in cells expressing endogenous Crm1-HA or Crm1ΔC-term-HA at 48h post EpiLC induction. Scale bar, 20 µm. **b,** Genome browser tracks showing Crm1, HA, and H3K27me3 occupancy at *Hoxa* locus in cells expressing endogenous WT Crm1, Crm1-HA (clones CA and CD), or Crm1ΔC-term-HA (clones D11 and D14) 48h post EpiLC induction. **c,** Average HA ChIP-Seq read density at Crm1 sites in cells expressing endogenous Crm1-HA (clones CA and CD) or Crm1ΔC-term-HA (clones D11 and D14) 48h post EpiLC induction. **d,** Average H3K27me3 ChIP-Seq read density at Crm1 sites in cells expressing endogenous Crm1-HA (clones CA and CD) or Crm1ΔC-term-HA (clones D11 and D14) 48h post EpiLC induction.

## Notes

### Competing Interest Statement

The authors have declared no competing interest.

